# Circulating exosomal PD-L1-targeting chimera for enhanced adoptive T cell transfer

**DOI:** 10.64898/2026.11.27.769801

**Authors:** So Hee Kim, Chan Ho Kim, Heegun Kang, Chaemin Lee, Chang Hyun Lee, Minji Ha, Joonsuk Chang, Seo Jeong Kong, Jae Hyung Park

## Abstract

Tumour-derived extracellular vesicles (TDEs) drive cancer progression by establishing immunosuppressive tumour microenvironments and pre-metastatic niches (PMNs), creating formidable barriers to adoptive T cell transfer (ACT) therapies. To address this, we developed CELTAC, a bifunctional “capture-and-disrupt” chimera designed to structurally ablate circulating PD-L1⁺ TDEs in the bloodstream. CELTAC selectively binds exosomal PD-L1 and destabilizes the vesicle membrane via a curvature-sensitive amphipathic helix. Its systemic administration effectively cleared circulating TDEs, dismantled physical barriers mediated by cancer-associated fibroblasts, and completely abrogated PMN-driven lung metastasis in orthotopic mouse model of breast cancer. By eradicating these systemic obstacles, CELTAC dramatically amplified the tumour infiltration and therapeutic efficacy of ACT. This direct structural ablation approach successfully overcomes immune exclusion, establishing CELTAC as a highly translatable modular platform for extracellular vesicle-mediated diseases.

## Main

Tumour-derived extracellular vesicles (TDEs) act as central orchestrators of cancer progression, constructing multi-layered barriers that render solid tumours refractory to immunotherapy ^1^. Locally, TDEs modulate the tumour microenvironment (TME) by reprogramming resident fibroblasts into cancer-associated fibroblasts (CAFs), thereby facilitating collagen deposition and forming a physical barrier to T lymphocytes infiltration ^2,3^. Concurrently, they deliver potent immunosuppressive signals that disable surrounding cytotoxic lymphocytes, establishing an immunological sanctuary within the TME ^4–8^. Beyond this local defense, circulating TDEs (cirTDEs) disseminate through the bloodstream to prime pre-metastatic niches (PMNs) in distant organs, profoundly increasing the potential of metastatic colonization ^9–11^. Consequently, this systemic dissemination drives tumour metastasis—a devastating clinical challenge that accounts for over 60% of cancer-related mortalities, even following the successful resection of the primary tumour ^12,13^.

Despite this urgent clinical need, therapeutic strategies that directly eliminate existing cirTDEs from systemic circulation remain entirely unexplored. Current interventions have been confined to pharmacological inhibition of intracellular vesicle biogenesis ^14–17^ or the localized removal of TDEs within tumour tissue ^18,19^. Crucially, however, it is the cirTDEs—rather than their tissue-resident counterparts—that exert a significantly greater impact on driving systemic immunosuppression and priming PMNs ^20,21^. Consequently, the selective and direct clearance of cirTDEs within the bloodstream stands as a missing link in oncology —an unachieved milestone required to dismantle the systemic checkpoints that drive immune exclusion and metastatic niche formation.

To bridge this gap, we developed CELTAC (Circulating Exosomal PD-L1-TArgeting Chimera), a conceptually unprecedented, bifunctional single-peptide molecule engineered to autonomously “capture and disrupt” cirTDEs. Distinct from targeted protein degradation (TPD) platforms like proteolysis-targeting chimera (PROTAC) or lysosome-targeting chimera (LYTAC) ^22,23^, CELTAC bypasses complex cellular machinery. Instead, it operates as a fully integrated peptide structure that simultaneously binds exosomal PD-L1 and neutralizes the vesicle membrane via a curvature-sensitive amphipathic helix (Fig. 1). Through *in silico* optimization and *in vitro* characterization of its variants, we maximized its specific disruption of PD-L1^+^ cirTDEs. Systemic administration of CELTAC effectively cleared cirTDEs from the bloodstream, thereby inhibiting PMN formation in the lung and disrupting the dense extracellular matrix. This approach significantly enhanced infiltration of cytotoxic T lymphocytes (CTLs), leading to improved therapeutic efficacy of adoptive T cell transfer (ACT) ^24–26^. Collectively, our findings establish the direct structural ablation of cirTDEs as a paradigm-shifting strategy to overcome immune exclusion, positioning CELTAC as a modular platform for targeting extracellular vesicle-mediated diseases.

**Fig. 1.**
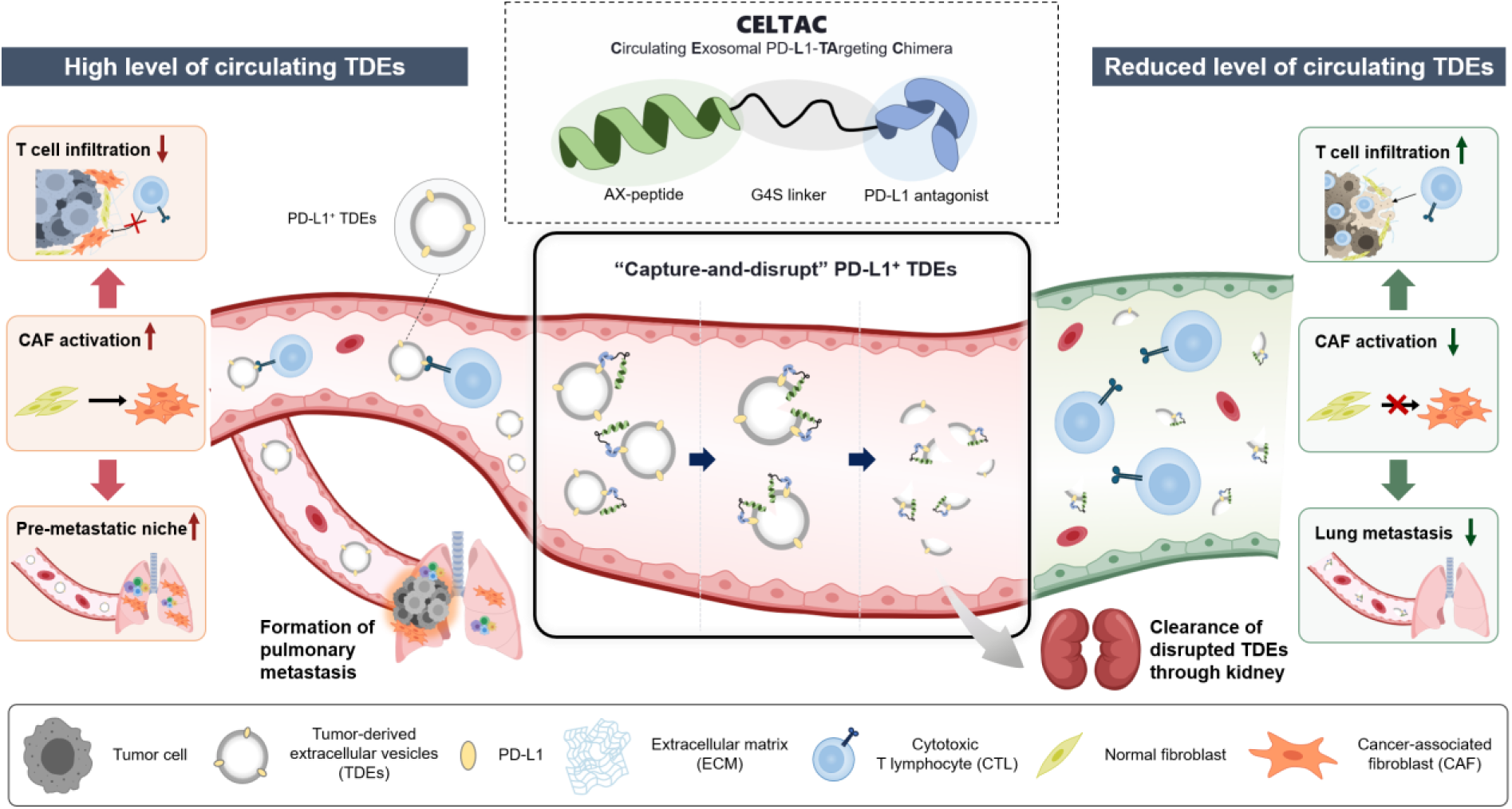
Schematic illustration of the dual-action mechanism of CELTAC in neutralizing physical barriers and inhibiting pre-metastatic niche formation. (1) CELTAC selectively binds to PD-L1 on cirTDEs, allowing its amphipathic helical domain to subsequently disrupt the vesicle membrane. (2) The structurally disrupted TDE fragments lose their capacity to reprogram resident fibroblasts into CAFs. (3) The depletion of cirTDEs alleviates the physical exclusion of T lymphocytes. (4) Consequently, CELTAC enhances the therapeutic efficacy of ACT while simultaneously attenuating PMN formation, thereby inhibiting systemic tumour metastasis.

## Results

### Molecular design and characterization of CELTAC

To selectively target PD-L1^+^ cirTDEs, we engineered a chimeric peptide comprising three functional domains: an alpha-helix TDE-disrupting peptide (AX) ^18^, a flexible glycine-serine (G4S) spacer ^27^, and a PD-L1-targeting moiety (PTM) ^28^. To minimize steric hindrance between the disruptive and targeting domains while optimizing their spatial arrangement, we prepared the AX alongside three chimeric variants featuring G4S spacers of varying lengths: AX conjugated directly to the PTM without a spacer (GS0), and variants separated by one (GS1), two (GS2), tandem G4S repeats. *In silico* structural modeling via AlphaFold2 confirmed that the engineered peptides successfully maintained their alpha-helical conformations (Fig. 2A) ^29^. Furthermore, based on the spatial proximity between the targeting moiety and the PD-L1 domain in the simulated models, all chimeric variants except GS0 exhibited high binding affinities (Fig. 2B)

**Fig. 2.**
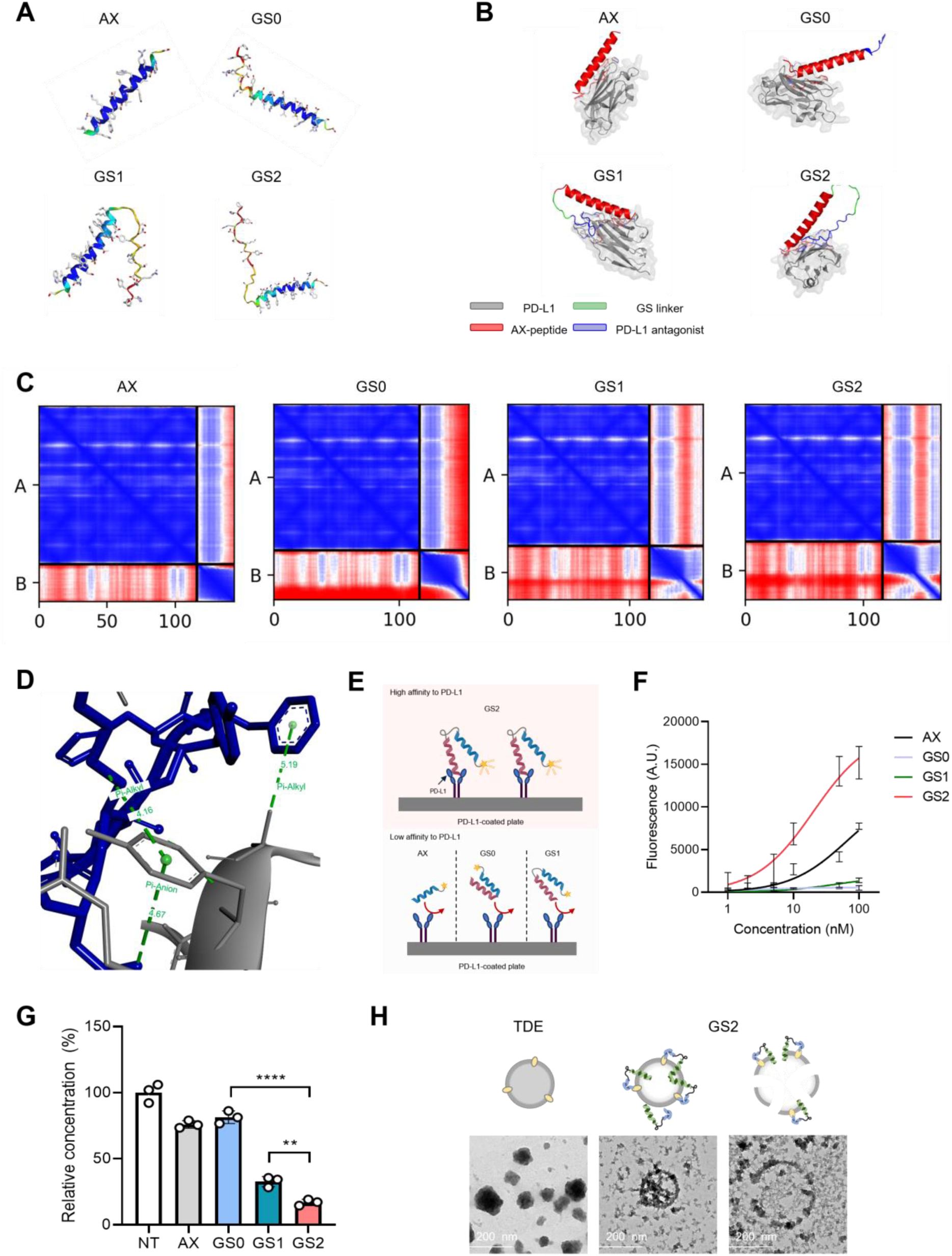
Rational design and characterization of CELTAC. (**A**) In silico prediction of the secondary structures of CELTAC variants harboring different G4S linker lengths. (**B**) AlphaFold-Multimer predictions of the binding interfaces between the CELTAC variants and the PD-L1 domain. (**C**) PAE plots for the CELTAC–PD-L1 complexes. (**D**) Visualization of the molecular docking (blue: PTM; grey: PD-L1). (**E**) Schematic illustration of the experimental setup for the binding assay. (**F**) Relative binding affinities of the CELTAC variants to PD-L1, quantified by fluorescence intensity. (**G**) Evaluation of TDE membrane disruption efficiency as a function of linker length (*n* = 3). (**H**) Schematic model and representative TEM images revealing the CELTAC-mediated ablation of TDEs. Data are presented as the mean ± SD. Statistical significance was calculated via one-way ANOVA or two-way ANOVA (\**p* < 0.05).

The predicted aligned error (PAE) plots provided compelling evidence for the spacer length’s role in determining intermolecular interaction and structural stability (Fig. 2C). Within the intra-domain regions, high confidence signals (dark blue) indicated that both the PD-L1 domain and AX retained stable secondary structures across all variants. Notably, in the inter-domain cross-regions representing the PD-L1 domain/peptide interface, the GS0 variant exhibited predominantly low confidence signals (red), indicative of unstable interactions and severe steric hindrance preventing stable binding. Conversely, distinct high confidence bands (white/light blue) emerged at the interaction interfaces for GS1 and GS2. These results demonstrate that an extended, flexible spacer effectively alleviates steric hindrance, permitting the targeting moiety to achieve a highly stable and favorable conformational proximity to the PD-L1 domain. The specific intermolecular interactions between the designed peptide and the PD-L1 domain can be further estimated by 3D-structural analysis of the binding interface. As shown in Fig. 2D, the PTM of the GS2 (blue) as the representative variant fits into the binding pocket of PD-L1 (grey), stabilized by a robust network of non-covalent interactions. This complex is predominantly mediated by hydrophobic and pi-interactions. Specifically, significant pi-alkyl interactions (4.16 Å and 5.19 Å) facilitate a tight fit between the aromatic rings and alkyl groups. Furthermore, the binding interface is anchored by a pi-anion interaction (4.67 Å).

To experimentally validate our structural predictions, the *in vitro* binding affinities of the designed peptides to PD-L1 were evaluated (Fig. 2, E and F). The control AX peptide exhibited a moderate binding signal, which is likely attributable to non-specific interactions, consistent with the structural modeling in Fig. 2C. Surprisingly, the GS0 and GS1 variants displayed weaker binding than the AX control, indicating that a severe lack of spatial flexibility induces steric hindrance, thereby impeding target engagement. Notably, the GS2 variant demonstrated the most robust binding capacity among all tested peptides, achieving an apparent dissociation constant (K_d_) of 20.13 nM. These results clearly demonstrate that the double G4S linker provides the optimal length to alleviate steric constraints and maximize PD-L1 targeting.

For subsequent *in vitro* assays, the murine triple-negative breast cancer cell line 4T1 was treated with interferon-gamma (IFN-γ) to generate PD-L1-enriched TDEs. Enzyme-linked immunosorbent assay (ELISA) analysis of the isolated TDEs revealed significantly upregulated surface expression of PD-L1, compared to both extracellular vesicles (EVs) derived from normal murine fibroblasts (NIH-3T3) and TDEs from untreated 4T1 cells (Supplementary Fig. 1). These PD-L1-enriched TDEs exhibited a unimodal size distribution similar to that of NIH-3T3-derived EVs (Supplementary Fig. 2A), alongside the typical expression of general EV markers relative to cell lysates (Supplementary Fig. 2B). These findings confirm that IFN-γ pre-treatment did not alter the physicochemical characteristics of the TDEs. Nanoparticle tracking analysis (NTA) revealed the dose-dependent disruption of TDEs by AX peptides (Supplementary Fig. 3). Under mild conditions for AX-mediated TDE disruption (2 μM AX), the GS0 peptide also induced a marginal decrease in particle concentration compared to the non-treated (NT) control (Fig. 2G). In contrast, GS1 and GS2 treatment led to a profound reduction in TDE numbers, achieving 67.3% and 83% disruption efficiencies, respectively. Notably, unlike GS1, the disruption efficiency of GS2 was highly dependent on PD-L1 expression levels (Supplementary Fig. 4). This indicates that its EV-disrupting capability is directly attributable to a superior binding affinity for PD-L1 on TDEs, corroborating the binding assay results shown in Fig. 2F. Subsequently, the morphological alterations of TDEs following treatment with the optimized CELTAC (GS2) were directly visualized using transmission electron microscopy (TEM). While untreated TDEs maintained an intact spherical morphology, GS2-treated TDEs displayed severe structural collapse, appearing as partially disrupted or fully fragmented vesicles (Fig. 2H). Taken together, these findings demonstrate that optimizing the spacer length is critical, and the GS2 variant represents the ideal structural conformation for maximizing the disruption of PD-L1^+^ TDEs.

### *In vitro* inhibition of CAFs transdifferentiation

Building upon the physicochemical characterization, we next evaluated the ability of GS2 to counteract the TDE-mediated induction of CAFs. After confirming the non-cytotoxic profile of the synthesized peptides (Supplementary Fig. 5), the cellular internalization of TDEs by fibroblasts was quantified via flow cytometry (Fig. 3A). Fluorescently labeled TDEs were pre-incubated with the different peptide variants prior to their application to NIH-3T3 cells. Strikingly, GS2 treatment inhibited TDE internalization by 83%, highlighting its robust potential to block CAF differentiation.

**Fig. 3.**
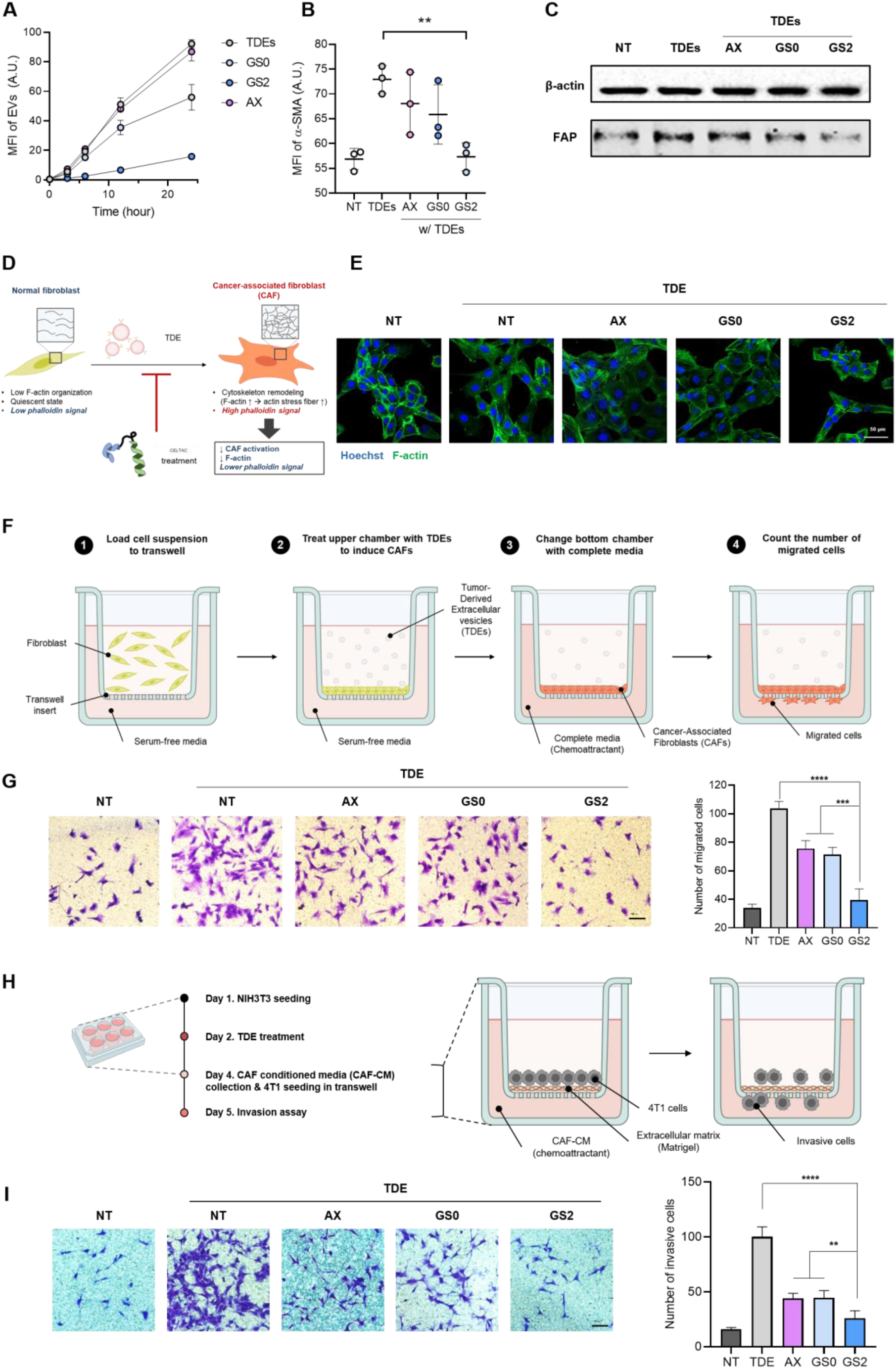
In vitro CELTAC-mediated inhibition of CAF transdifferentiation. **(A**) Flow cytometric quantification of the cellular uptake of TDEs pre-incubated with each CELTAC variant (*n* = 3). (**B**) Flow cytometric analysis of α-SMA expression in NIH-3T3 cells following incubation with CELTAC-pretreated TDEs (*n* = 3). (**C**) Western blot analysis of FAP expression in NIH-3T3 cells exposed to CELTAC-pretreated TDEs. (**D**) Schematic model illustrating TDE-driven CAF transdifferentiation and subsequent morphological alterations. (**E**) Representative fluorescence images of F-actin cytoskeletal rearrangements in NIH-3T3 cells across different TDE treatment groups. (**F**) Schematic depiction of the in vitro migration assay setup. (**G**) Representative micrographs and quantitative analysis of CAF migration (*n* = 3). (**H**) Schematic depiction of the tumour cell invasion assay. (**I**) Representative micrographs and quantitative analysis of tumour cell invasion (*n* = 3). Data are presented as the mean ± SD. Statistical significance was evaluated using one-way ANOVA (\**p* < 0.05, \*\**p* < 0.01, \*\*\**p* < 0.001, \*\*\*\**p* < 0.0001).

To further investigate this functional outcome, the expression levels of representative CAF markers, alpha-smooth muscle actin (α-SMA) and fibroblast activation protein (FAP), were analyzed in fibroblasts, following incubation with TDEs (Fig. 3, B and C). As the structurally disrupted TDEs failed to undergo cellular internalization, fibroblasts exposed to GS2-pretreated TDEs exhibited negligible expression of both α-SMA and FAP. To visually confirm the inhibition of CAF activation, we assessed morphological changes and cytoskeletal rearrangements in the fibroblasts via F-actin staining (Fig. 3D). Following TDE treatment alone, the fibroblasts displayed a dramatically enlarged morphology characterized by prominent, highly organized F-actin stress fibers, which are classical hallmarks of CAF activation (Fig. 3E) ^30^. In contrast, fibroblasts incubated with GS2-pretreated TDEs maintained a quiescent morphology without prominent stress fibers, closely resembling the untreated control group. These morphological observations strongly corroborate our marker expression data, providing visual evidence that GS2 effectively abrogates TDE-mediated CAF transdifferentiation.

Upon transdifferentiation into CAFs, these cells acquire distinct phenotypic traits, including enhanced migratory capacity and the ability to promote the invasion of surrounding tumour cells ^31^. In a transwell migration assay, TDE-treated fibroblasts exhibited a 3-fold higher migration rate toward a chemoattractant compared to untreated fibroblasts (Fig. 3, F and G). Notably, while pretreatment of TDEs with the AX peptide alone or the GS0 variant only marginally reduced the number of migrating cells, GS2 treatment dramatically suppressed this migration by 62% relative to the TDE-treated group, demonstrating the successful inhibition of CAF transdifferentiation. Furthermore, fibroblasts activated by TDE treatment significantly promoted the invasion of tumour cells through a Matrigel matrix (Fig. 3, H and I). Consistent with migration data shown in Fig. 3G, the GS2-mediated prevention of TDE internalization effectively blocked fibroblast-to-CAF transdifferentiation, which subsequently reduced the number of invading tumour cells by 73% compared to the TDE-treated control group.

### *In vivo* efficacy of CELTAC in cirTDE disruption and tumour immune remodeling

Encouraged by our promising *in vitro* findings, we next evaluated the *in vivo* efficacy of the CELTAC variants in disrupting cirTDEs. To facilitate their detection in plasma and major organs, TDEs were first conjugated with a Cy5.5 fluorophore. Thirty minutes after the systemic administration of the labeled TDEs, the respective peptides were injected intravenously (Fig. 4A). As shown in Fig. 4B, the natural clearance of TDEs occurred in a time-dependent manner, independent of treatment with either the AX or GS0 peptide. Conversely, GS2 administration dramatically impacted the clearance kinetics of plasma cirTDEs. At 2 hours post-injection, the optimal time point for GS2-mediated TDE disruption, the plasma fluorescence intensity of the TDEs was markedly reduced to 49.6% relative to the NT control baseline. Furthermore, the *in vivo* biodistribution of TDEs was significantly altered. Previous studies have established that breast cancer cells exhibit a strong tropism for the lungs, often leading to pulmonary metastasis ^32,33^. Consequently, breast cancer-derived TDEs have also been reported to preferentially accumulate in the lungs, driving the formation of a pre-metastatic niche and the induction of CAFs ^34^. As shown in Supplementary Fig. 6, GS2 treatment effectively inhibited the pulmonary accumulation of TDEs, yielding a decreased area under the curve (AUC) value (57.14 ± 8.154) compared to the control groups (NT: 105.7 ± 11.42, AX: 108.0 ± 16.57, and GS0: 109.2 ± 20.10). This suggested that the GS2-mediated disruption of TDEs prevented their active accumulation in pulmonary tissues. Conversely, the accumulation of GS2-treated TDEs was markedly increased in the kidneys. Specifically, the GS2 group exhibited an enhanced AUC value of 274.2 ±24.94 compared to the control groups (NT: 179.5 ± 24.28, AX: 190.2 ± 28.12, and GS0: 178.7 ± 30.73), strongly suggesting the renal clearance of the disrupted TDE fragments. In other major organs, including the liver, spleen, and heart, the *in vivo* accumulation levels of TDEs remained unaffected by the peptide treatments over the 24-hour observation period. Collectively, these results suggest that GS2 effectively hindered the active accumulation of TDEs, instead facilitating their renal clearance.

**Fig. 4.**
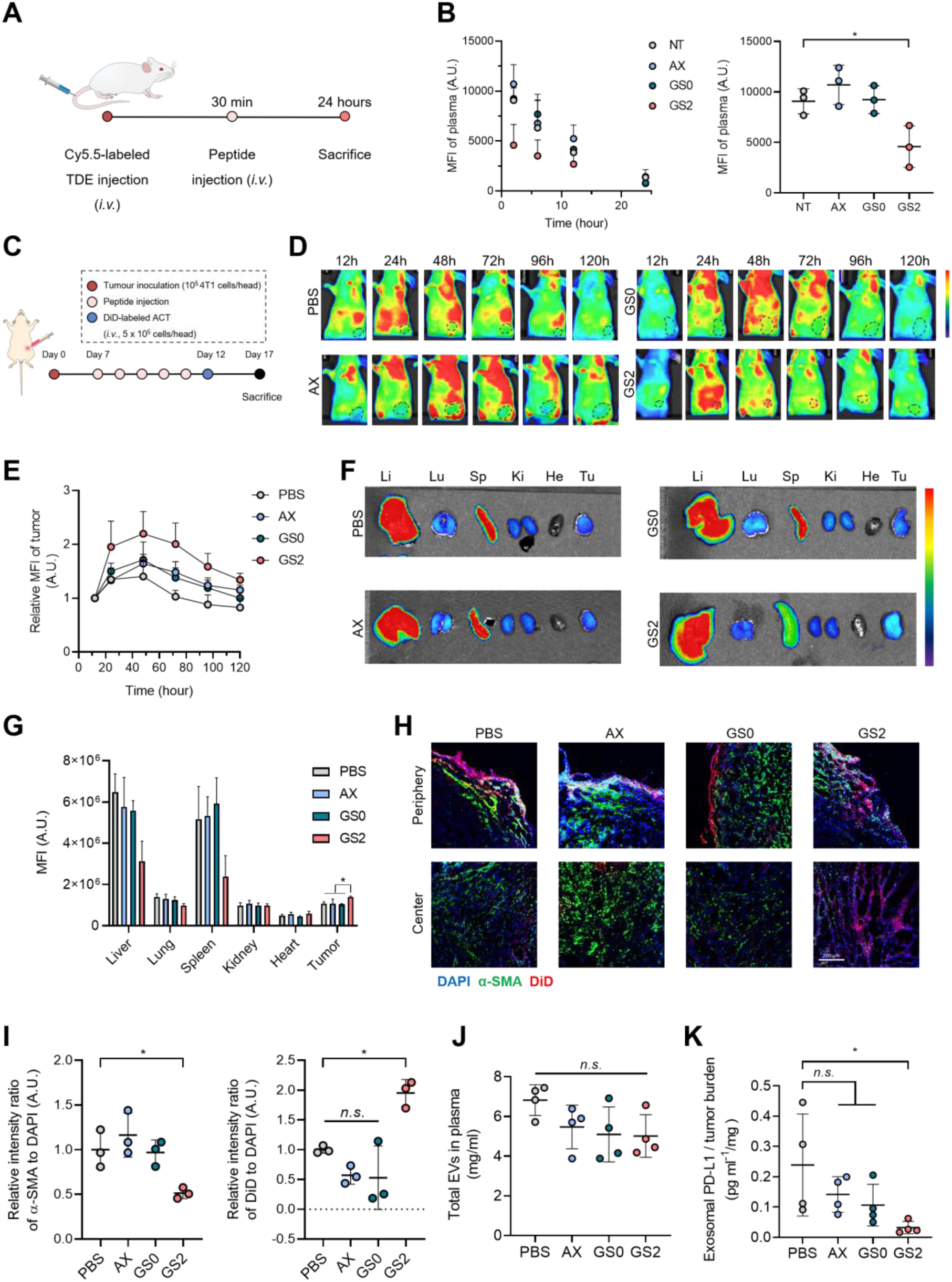
*In vivo* cirTDE disruption and TME remodeling by CELTAC. (**A**) Schematic illustration of the treatment regimen in orthotopic 4T1 tumour-bearing mice. (**B**) Plasma pharmacokinetics of cirTDEs and their relative concentrations at 2 h post-injection, quantified by MFI (*n* = 3). (**C**) Schematic illustration of the ACT treatment regimen in orthotopic 4T1 tumour-bearing mice. (**D**) Whole-body fluorescence imaging of DiD-labeled T lymphocytes in tumour-bearing mice. Dotted circles indicate tumour tissues. (**E**) Intratumoural DiD fluorescence intensity as a function of time (*n* = 3). (**F**) Ex vivo fluorescence imaging of excised major organs. (**G**) Quantification of *ex vivo* fluorescence signals in the major organs. (**H**) Representative immunofluorescence images of tumour sections, evaluating CAF distribution (α-SMA) and T lymphocyte infiltration (DiD). (**I**) Quantitative analysis of α-SMA and DiD fluorescence intensities in the center region (*n* = 3). (**J**) Total plasma EV concentrations determined via BCA assay (*n* = 4). (**K**) Systemic exosomal PD-L1 levels quantified by ELISA (*n* = 4). Data are presented as mean ± SD. Statistical significance was evaluated using one-way ANOVA (\**p* < 0.05).

To monitor the fate of injected T lymphocytes following CELTAC treatment, lipophilic dye-labeled T lymphocytes were administered into a 4T1 orthotopic tumour model, and their *in vivo* biodistribution was evaluated using a real-time optical imaging system (Fig. 4C and D). As shown in the representative fluorescence images, T lymphocytes failed to infiltrate the tumour tissue in the control groups (treated with PBS, AX, or GS0). In contrast, GS2 treatment successfully facilitated T lymphocytes accumulation within the TME at 24 h post-administration. This observation was consistent with the quantitative analysis of the mean fluorescence intensity (MFI) in the tumour tissue, which was monitored for up to 120 h post-T lymphocytes administration (Fig. 4E). Specifically, the GS2-treated group exhibited an increased AUC value (196.2 ± 12.43) compared with the control groups (PBS: 119.8 ± 6.84, AX: 148.6 ± 5.38, GS0: 147.9 ± 7.53). As depicted in the representative *ex vivo* images acquired at 120 h post-administration, the tumour tissues harvested from the GS2-treated group exhibited substantially higher fluorescence compared to the control groups, indicating the successful infiltration of T lymphocytes (Fig. 4F). This observation was corroborated by the quantitative biodistribution data, which revealed a 1.3-fold increase in fluorescence intensity relative to the PBS-treated group, thereby confirming the enhanced infiltration of T lymphocytes into the TME (Fig. 4G).

For the PBS-treated group, tumour cryosections exhibited widespread α-SMA expression, indicating the accumulation of CAFs in both the peripheral and central regions (Fig. 4H). Notably, injected DiD-labeled T lymphocytes were sequestered exclusively within the tumour periphery, a hallmark of the physically exclusionary TME typical of solid tumours ^35^. Tumours from the AX- and GS0-treated groups displayed a similar TME, featuring dense CAF networks and excluded T lymphocytes. In contrast, GS2 treatment profoundly suppressed intratumoural CAF transdifferentiation—a direct functional consequence of TDE ablation—which in turn permitted the robust deep infiltration of adoptively transferred T lymphocytes into the tumour core. Quantitative analysis revealed that GS2 treatment decreased α-SMA expression to 0.51-fold and amplified intratumoural T lymphocytes infiltration to 1.95-fold compared to the PBS-treated control (Fig. 4I). To elucidate the underlying mechanism *in vivo*, we isolated and quantified total and PD-L1-expressing EVs from systemic circulation. While total EV concentrations, measured via bicinchoninic acid (BCA) assay, remained stable across all treatment groups (Fig. 4J), the subpopulation of PD-L1-expressing EVs—primarily of tumour origin—was drastically reduced following GS2 administration (Fig. 4K). Quantitative ELISA revealed that GS2 treatment suppressed systemic exosomal PD-L1 levels to merely 13% of those in the PBS-treated control group. Consistent with our *in vitro* findings that TDE ablation halts CAF activation, these *in vivo* reductions in the intratumoural CAF population and the concomitant surge in T lymphocytes infiltration are directly attributable to the GS2-mediated systemic clearance of cirTDEs.

### *In vivo* therapeutic efficacy of CELTAC

Encouraged by the robust TDE-disrupting capability of CELTAC, we next evaluated its potential to potentiate ACT efficacy against solid tumours. CELTAC variants were administered to mice bearing orthotopic 4T1 tumours, followed by a standard ACT regimen comprising lymphodepletion, the adoptive transfer of pre-isolated T lymphocytes from 4T1 tumour-bearing mice, and intratumoural IL-12 injection (Fig. 5A). The ACT regimen alone yielded insufficient anti-tumour efficacy (Fig. 5B), which might be attributed to the physical fibrotic barriers established by CAFs ^36^. Strikingly, compared to the control variants (AX and GS0), the GS2+ACT treatment unleashed robust anti-tumour immunity, achieving an 83.5% tumour growth inhibition (TGI) and demonstrating a profound synergistic effect over ACT alone (Fig. 5C). These therapeutic outcomes were further corroborated by macroscopic evaluations of excised tumours (Fig. 5D) and their terminal weights (Fig. 5E). Collectively, these data establish that the structurally optimized GS2 effectively ablates cirTDEs, inhibiting CAF transdifferentiation and thereby removing the barriers to ACT-mediated tumour suppression. Importantly, this combinatorial regimen exhibited an excellent safety profile, with no significant body weight fluctuations observed throughout the treatment duration (Fig. 5F).

**Fig. 5.**
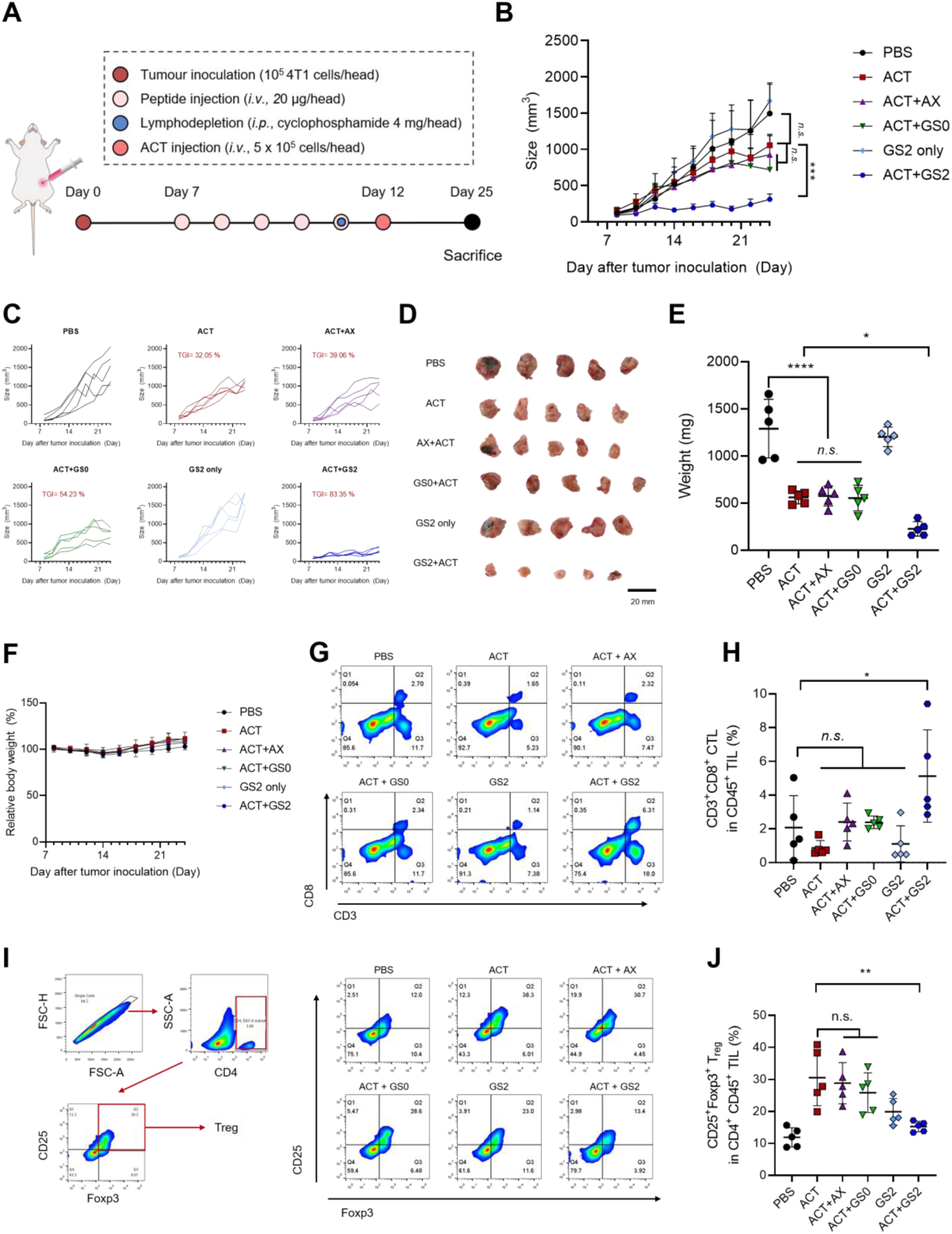
*In vivo* therapeutic efficacy of ACT potentiated by CELTAC. (**A**) Schematic representation of the combinatorial treatment regimen (CELTAC variants and ACT) in orthotopic 4T1 tumour-bearing mice. Mean (**B**) and individual (**C**) tumour growth trajectories monitored from day 8 post-inoculation (*n* = 5). (**D**) Representative macroscopic images of excised tumours on day 25. (**E**) Terminal tumour weights at day 25 post-inoculation. (**F**) Body weight profiles monitored from day 8 post-inoculation to assess systemic toxicity. (**G**) Representative flow cytometry plots depicting CTL infiltration within the CD45⁺ TIL population. (**H**) Quantitative frequency of CD3⁺CD8⁺ CTLs among CD45⁺ TILs (*n* = 5). (**I**) Gating strategy and representative flow cytometry plots for identifying Tregs. (**J**) Quantitative frequency of CD25⁺Foxp3⁺ Tregs within the CD4⁺CD45⁺ population (*n* = 5). Data are presented as mean ± SD. Statistical significance was evaluated using one-way ANOVA (\**p* < 0.05, ** *p* < 0.01, *** *p* < 0.001).

To elucidate the immunological mechanisms underlying the GS2-mediated anti-tumour efficacy, we profiled the immune cell phenotypes within the tumour tissue. It is well established that successful ACT ignites the cancer-immunity cycle, effectively remodeling the TME and driving the expansion of both endogenous CTLs and adoptively transferred T lymphocytes ^37^. Conversely, regulatory T lymphocytes (Tregs) are selectively expanded by the immunosuppressive TME and serve as formidable inhibitors of adoptive T lymphocytes function ^38^. Therefore, we focused on investigating the profile of the CTL and Treg populations within the TME. Interestingly, only GS2+ACT regimen significantly augmented the proportion of CD3⁺CD8⁺ CTLs among CD45⁺ tumour-infiltrating lymphocytes (TILs) by 1.47-fold relative to the PBS-treated group (Fig. 5, G and H). This observation indicates the successful activation of a robust anti-tumour immune response, corroborating our therapeutic efficacy results. In contrast, the control ACT groups (ACT alone, ACT+AX, and ACT+GS0) exhibited a marked elevation in the proportion of CD25⁺Foxp3⁺ Tregs among CD4⁺ TILs (Fig. 5, I and J). This immunosuppressive shift is a hallmark of ACT failure, indicating that their limited anti-tumour efficacy was driven by both Treg-mediated suppression and the defective infiltration of effector T lymphocytes ^39^. Notably, the ACT+GS2 group significantly reduced the Treg population by 50% relative to ACT monotherapy. This profound reduction indicates the successful reprogramming of the TME into an immune-permissive state, driven by the robust infiltration of adoptively transferred T lymphocytes.

### Inhibition of tumour metastasis

On day 25 of the therapeutic regimen shown in Fig. 5A, lung metastasis was assessed using India ink staining (Fig. 6A). Macroscopic examination of the lungs, harvested from PBS-treated tumour-bearing mice, revealed prominent metastatic nodules (red arrows). In contrast, all ACT-treated groups (ACT, ACT+AX, ACT+GS0, and ACT+GS2) exhibited an absence of macroscopic nodules, demonstrating robust ACT-mediated suppression of metastatic dissemination ^40^. Interestingly, GS2 monotherapy also partially attenuated the formation of these lesions, ascribed to GS2-mediated cirTDE depletion. For the microscopic evaluation of the tissues, histological analysis was performed using H&E staining (Fig. 6B). Consistent with the India ink results, lungs from the PBS- and GS2 monotherapy-treated mice displayed severe metastasis (red arrows). Importantly, while the ACT control groups (ACT, ACT+AX, and ACT+GS0) lacked macroscopic nodules, microscopic examination revealed the presence of micro-metastases. In striking contrast, lungs from the ACT+GS2-treated group remained completely clear of metastasis at both the macroscopic and microscopic levels.

**Fig. 6.**
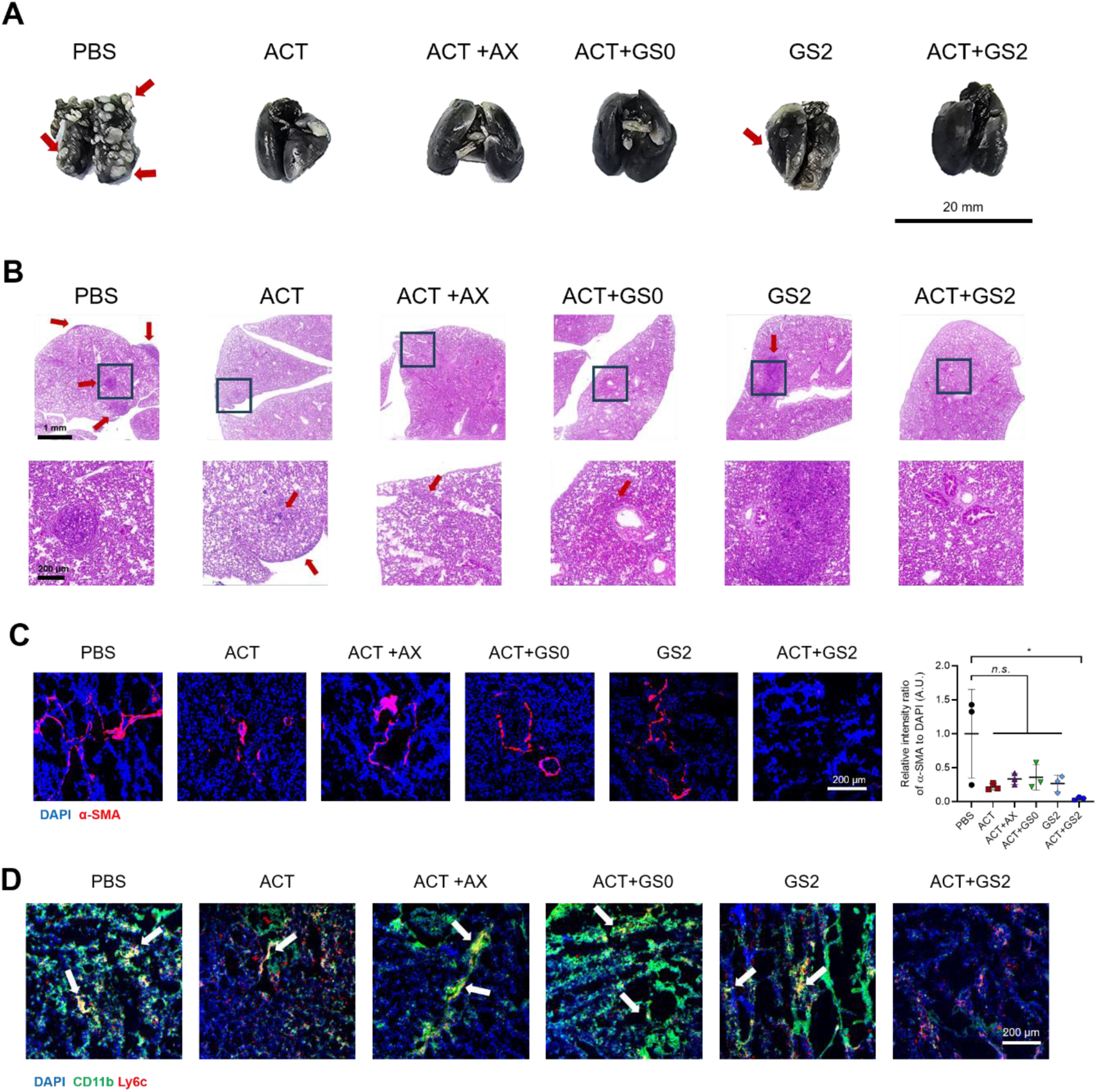
Prevention of metastatic niche formation by CELTAC. **(A**) Representative macroscopic photographs of India ink-stained lungs (red arrows: metastatic nodules). (**B**) Histological evaluation of lung tissues via H&E staining (red arrows: micro-metastases). (**C**) Representative confocal immunofluorescence images of α-SMA⁺ CAFs in lung tissues with the corresponding quantification (*n* = 3). (**D**) Representative confocal immunofluorescence images of lung-infiltrating CD11b⁺ Ly6C⁺ MDSCs (white arrows: MDSCs) Data are presented as mean ±SD. Statistical significance was determined via one-way ANOVA (\**p* < 0.05).

To further elucidate the underlying mechanism, we performed immunofluorescence staining to detect CAFs, as indicated by α-SMA expression in the lung tissues (Fig. 6C). Tissue sections from all control groups (PBS, ACT, ACT+AX, ACT+GS0, and GS2) exhibited prominent α-SMA expression, reflecting CAF-driven PMN formation. Remarkably, the combination therapy (ACT+GS2) completely abrogated α-SMA expression throughout the tissue. Quantitative analysis of the immunofluorescence images confirmed a significant suppression of α-SMA levels by the combination treatment, demonstrating that the systemic depletion of cirTDEs successfully impedes TDE-mediated PMN formation in the lungs. Myeloid-derived suppressor cells (MDSCs), recognized as potent immunosuppressors within the metastatic niche ^41^, were visualized via immunofluorescence labeling of CD11b and Ly6C (Fig. 6D). In the control groups, which exhibited pronounced metastatic burdens, prominent regions co-expressing both CD11b and Ly6C were observed, indicative of robust MDSC accumulation ^42^. Conversely, lungs harvested from the combination therapy group displayed spatially distinct expression of CD11b and Ly6C, confirming the absence of MDSCs. These decoupled signals likely correspond to distinct lung-resident populations: the isolated CD11b⁺ signal (green) identifies standard myeloid subsets (e.g., monocytes, neutrophils, and dendritic cells), whereas the isolated Ly6C⁺ signal (red) represents the constitutive expression on vascular endothelial cells ^43,44^. Collectively, these results suggest that GS2-mediated TDE depletion strongly inhibits PMN formation in the lungs, thereby enhancing the efficacy of ACT therapy.

## Discussion

TDEs orchestrate an immunosuppressive TME by suppressing resident immune cells (e.g., T lymphocytes, dendritic cells, macrophages, and NK cells) ^4–7^, reprogramming fibroblasts into CAFs ^2,3^, and promoting MDSC activation ^8^. Furthermore, they systemically establish PMNs, which seed the potential for tumour metastasis and recurrence, thereby undermining the efficacy of cancer immunotherapy and significantly worsening clinical outcomes. Given that metastasis accounts for over 60% of cancer-related mortalities in solid tumours, the systemic elimination of TDEs has emerged as an indispensable prerequisite for successful immunotherapeutic interventions. Recognizing this critical need, various strategies have been explored to target TDEs. For instance, combination therapies employing small-molecule EV biogenesis inhibitors alongside immune checkpoint inhibitors (ICIs) have been investigated to block TDE production ^15,16^. Additionally, the physical clearance of cirTDEs via extracorporeal hemodialysis has been shown to augment anti-tumour therapeutic efficacy ^45,46^. Building upon these concepts, our previous studies adapted an antiviral peptide ^47^ to directly deplete TDEs; intratumoural administration of this peptide successfully improved ICI efficacy ^18^, while a TME-responsive formulation demonstrated enhanced therapeutic outcomes for both ICIs and ACT ^19^.

To advance the systemic depletion of TDEs, we engineered CELTAC —a chimeric peptide composed of an AX domain, a G4S linker, and a PTM—specifically designed to capture and disrupt PD-L1⁺ cirTDEs in the bloodstream. This structural design selectively targets TDEs by recognizing surface PD-L1 as a tumour-specific marker. Upon binding, the AX sequence destabilizes and disrupts the EV membrane without inducing cytotoxicity, driven by its inherent curvature-sensing mechanism. To ensure the independent functionality of both the targeting and disrupting domains, a highly flexible G4S spacer was incorporated. The optimal linker length was rigorously determined using AlphaFold2-multimer-based *in silico* modeling (Fig. 2, A to D) and subsequently validated through *in vitro* assays (Fig. 2, F and G). Consequently, the CELTAC construct harboring two tandem G4S repeats (GS2) emerged as the most potent candidate for our cirTDE-disrupting platform.

In the *in vitro* CAF induction assay, GS2 potently blocked the internalization of TDEs by fibroblasts through the structural disruption of the vesicles (Fig. 3A). Consequently, this disruption prevented the phenotypic transition of fibroblasts, sustaining significantly lower expression of CAF markers (α-SMA and FAP) and inhibiting F-actin remodeling compared with the TDE-treated control group (Fig. 3, B to E). Ultimately, GS2 treatment robustly suppressed CAF-associated functional hallmarks, including enhanced migration and the ability to promote tumour cell invasion (Fig. 3, G and I). Subsequent *in vivo* biodistribution studies definitively validated the systemic targeting capability of GS2. Systemic GS2 administration successfully cleared pre-injected TDEs, eliminated their accumulation in the lungs, and facilitated their renal clearance (Fig. 4B), highlighting its capacity to preemptively inhibit PMN formation in lung tissues. Furthermore, GS2 treatment significantly enhanced the tumour infiltration of adoptively transferred T lymphocytes (Fig. 4, D to G), a phenomenon directly attributable to the GS2-mediated suppression of CAFs within the TME (Fig. 4, H and I). This mechanism was supported by the quantification of plasma TDE concentrations, which confirmed that GS2 monotherapy selectively and significantly depleted PD-L1⁺ cirTDEs (Fig. 4, J and K).

Building upon these insights, the therapeutic synergy of GS2 in combination with ACT was further evaluated. Notably, compared with ACT monotherapy, the co-administration of GS2 with ACT led to markedly greater tumour regression (Fig. 5, B to E). These observations suggest that GS2-mediated TDE disruption functions primarily to dismantle immunosuppressive TME barriers rather than acting as a direct cytotoxic agent. In line with this rationale, the robust anti-tumour efficacy of the combination therapy was accompanied by favorable alterations in the tumour immune landscape, including enhanced TIL and a diminished Treg population (Fig. 5, G to I). In the metastasis evaluation, the combination therapy remarkably suppressed lung metastasis compared with the PBS-treated control group (Fig. 6A). Interestingly, GS2 monotherapy also partially reduced the metastatic burden; this indicates that while GS2 monotherapy alone yielded negligible efficacy against the primary tumour, the systemic depletion of cirTDEs effectively hindered metastatic progression. Furthermore, histological evaluation via H&E staining for micro-metastases revealed that the combination therapy completely abrogated tumour metastasis compared with all other control groups (PBS, ACT, ACT+AX, ACT+GS0, and GS2) (Fig. 6B). These macroscopic and histological findings were further corroborated by immunobiological analyses confirming the suppression of CAFs and MDSCs (Fig. 6, C and D).

In conclusion, this study establishes the CELTAC platform as a novel “capture-and-disrupt” strategy designed to neutralize circulating pathological EVs, notably TDEs, directly within the bloodstream. Using the optimized construct, GS2, we demonstrate that this approach systematically dismantles the three hallmark pathogenic mechanisms of cirTDEs: the construction of CAF-mediated physical barriers, the induction of immunological barriers via immune cell exhaustion, and the establishment of PMN-driven metastasis. By eradicating these systemic obstacles, CELTAC robustly amplifies the therapeutic efficacy of ACT while completely halting metastatic dissemination. Crucially, the modular architecture of CELTAC facilitates the rapid customization of its targeting moieties, enabling broad applicability and seamless integration with existing therapeutic regimens. Given the emerging paradigm of EV-driven various tumours, the CELTAC strategy offers a highly translatable platform to expand the frontiers of current treatments, particularly across oncological and inflammatory diseases.

## Materials and methods

### Materials

All chemicals, reagents, antibodies, and assay kits used in this study are listed in Supplementary Table 1

### Peptides

The alpha-helix peptide (AX) and a series of CELTAC derivatives (GS0, GS1 and GS2)-which consist of the AX domain, a PD-L1 antagonist peptide, and varying lengths of G4S linkers-were chemically synthesized by HLB pep (Gwangju, Republic of Korea). All peptides were supplied as lyophilized powders with a purity of > 90%. The detailed amino acid sequences of all four peptides are provided in Supplementary Table 2. For *in vitro* experiments, the lyophilized peptides were initially dissolved in dimethyl sulfoxide (DMSO) at a concentration of 2 mg/mL to prepare stock solutions and aliquots were stored at −20°C. Immediately prior to use, the aliquots were thawed and diluted in PBS to ensure the DMSO concentration was maintained below 1 % (v/v), followed by final dilution into appropriate culture medium. For *in vivo* studies, the lyophilized peptides were directly reconstituted in PBS to a concentration of 0.6 mM. This solution was subsequently diluted 10-fold in PBS immediately before administration to the mice (100 μL injection volume per mouse).

### *In silico* structural modeling of CELTAC variants and PD-L1 binding

To elucidate the conformational landscape of the designed peptides, *in silico* structure prediction was performed using AlphaFold2. The sequences of the AX peptide and the CELTAC derivatives (GS0, GS1, GS2)—incorporating the AX domain, varying lengths of GGGGS (G4S) linkers, and a PD-L1 antagonist—were modeled to evaluate their secondary structural stability. The analysis focused on the maintenance of the α-helical fold within the AX domain and the conformational flexibility provided by the GS linkers. Structural models were ranked based on their predicted Local Distance Difference Test (pLDDT) scores, with the highest-confidence configurations selected for further analysis. All structural renderings and visualizations were generated using BIOVIA Discovery Studio 2025 (Dassault Systèmes, San Diego, CA).

The structural basis of the peptide-protein interactions was determined through *in silico* multimeric docking using AlphaFold-Multimer ^29^. This approach identified the most sterically favorable binding poses and evaluated how linker length influences the spatial orientation of the antagonist relative to the PD-L1 extracellular domain ^28^. The binding feasibility and relative affinity of the predicted complexes were quantitatively validated using in silico residue-level contact analysis and PAE metrics. Inter-chain distance matrices were generated to map the Cα–Cα proximity between the PD-L1 residues (Chain A) and the CELTAC variants (Chain B). In the heatmaps, blue regions signify high-proximity contacts (<10 Å), indicating stable interfacial interactions, while red regions represent spatial separation. The reliability of these predicted interfaces was further corroborated by PAE values, where minimized error scores between the two chains served as a computational proxy for enhanced binding affinity and conformational stability.

### Cell lines and animals

The 4T1 murine mammary carcinoma (CRL-2539, American Type Culture Collection) cell line was cultured in RPMI 1640 (Capricorn Scientific) supplemented with 10% FBS and 1% antibiotic-antimycotic (100 U mL⁻¹). The NIH-3T3 murine fibroblast (21658, Korean Cell Line Bank) cell line was cultured in DMEM (Capricorn Scientific) supplemented with 10% FBS and 1% antibiotic-antimycotic (100 U mL⁻¹). For all *in vitro* experiments, cells were maintained at 37 °C in a humidified incubator with 5% CO₂.

For *in vivo* experiments, 5- to 6-week-old female BALB/c and BALB/c nude mice were purchased from Orient Bio and maintained under specific-pathogen-free conditions. All experiments involving live animals were conducted in compliance with relevant ethical regulations and protocols (No. SKKUIACUC2026-01-20-1) approved by the Institutional Animal Care and Use Committee (IACUC) of Sungkyunkwan University.

### Isolation of Extracellular Vesicles

For *in vitro* EV isolation, the NIH-3T3 and 4T1 cell lines were selected as PD-L1^low^ and PD-L1^high^ models, respectively. NIH-3T3 cells at 70–80% confluency were washed twice with PBS and subsequently cultured in serum-free DMEM for 24 h. To obtain PD-L1^high^ EVs, 4T1 cells were pre-treated with 10 ng/mL of IFN-γ, washed twice with PBS, and cultured in serum-free RPMI medium for 24 h. These PD-L1^high^ EVs from 4T1 cells were used as TDEs in further *in vitro* analysis. Cell supernatants were collected and sequentially centrifuged at 300 × g for 5 min and 2500 × g for 20 min at 4 °C to remove dead cells, debris, and large vesicles. The supernatant was then passed through a 0.22-μm filter and concentrated using a tangential flow filtration system equipped with an Omega membrane filter capsule (MWCO = 100 kDa; Pall Corporation).

For *in vivo* isolation of TDEs, cell-free plasma was obtained from mouse blood samples. TDEs were subsequently isolated using a Total Exosome Isolation Kit (Invitrogen) according to the manufacturer’s protocol.

### *In vitro* PD-L1 binding affinity assay

The relative binding affinities of the CELTAC variants to PD-L1 were evaluated using a mouse PD-L1 ELISA kit (DY1019-05, R&D Systems) according to the manufacturer’s instructions, with minor modifications to facilitate fluorescence-based detection. All incubation and washing steps were performed at room temperature (RT). Specifically, high-binding microplates were coated with the capture antibody provided in the kit via overnight incubation at RT. Following three washes with wash buffer, the wells were blocked with blocking buffer for 1 h to minimize non-specific interactions. Subsequently, recombinant mouse PD-L1 protein (standard provided in the kit) was diluted to 300 pg/mL and incubated for 2 h to ensure stable target immobilization on the plate surface. To detect the binding interaction, the peptide variants were fluorescently labeled with Flamma 675 maleimide ^19^. Instead of the secondary detection antibody supplied with the kit, these labeled peptides were introduced to the PD-L1-coated wells at varying concentrations (1, 2, 5, 10, 50, and 100 nM) and incubated for 2 h at RT. After washing three times to remove unbound fractions, the fluorescence intensity was measured using a multi-mode microplate reader (λex = 660 nm, λem = 700 nm) (BioTek Instruments Inc., Winooski, VT, USA).

### Quantification and morphological analysis of TDE disruption

To evaluate the TDE-disrupting efficacy of the peptides, TDE suspensions (2 × 10⁹ particles/mL in PBS) were incubated with or without the peptides at a final concentration of 2 μM for 2 h at RT. Following incubation, the suspensions were passed through a 0.22-μm syringe filter to remove any aggregates or large membrane debris. The concentration and size distribution of the remaining intact TDEs were then quantified using Nanoparticle Tracking Analysis (NTA; NanoSight LM10, Malvern Panalytical). To correlate this quantitative reduction with physical membrane disruption, the morphological alterations of the TDEs were visualized via transmission electron microscopy (TEM; JEM-2100F, JEOL, Tokyo, Japan). For TEM sample preparation, the TDE suspensions pre-treated with peptides were loaded onto 200-mesh carbon film-coated grids and incubated for 4 h. The grids were negatively stained with UranyLess EM Stain (22409, Electron Microscopy Sciences, Hatfield, PA, USA) for 1 min, followed by lead citrate (22410, Electron Microscopy Sciences) for 1 min, and subsequently washed three times with distilled water.

### TDE-mediated CAF transdifferentiation

To induce the differentiation of NIH-3T3 fibroblasts into CAFs, TDE suspensions (2 × 10⁹ particles/mL) were pre-incubated with or without 2 μM of the peptide variants (AX, GS0, and GS2) for 2 h at RT. To ensure the removal of any aggregates or large membrane debris, all mixtures were passed through a 0.22-μm syringe filter immediately prior to use in subsequent assays. The pre-treated TDE suspensions were then added to the NIH-3T3 culture medium.

### Cellular uptake of TDEs

For the quantification of TDE internalization, TDEs were fluorescently labeled with DiO dye according to previous study prior to peptide treatment ^48^. NIH3T3 cells were treated with the DiO-labeled TDEs that had been pre-incubated with the 2 μM of AX, GS0, GS2 peptides. At 3, 6, 12, 24 h post-treatment of TDEs, the cells were harvested, and the MFI was measured via flow cytometry (MACSQuant VYB, Miltenyi Biotec, Bergisch Gladbach, Germany) to evaluate the uptake kinetics.

### Detection of CAF activation-related markers

To assess the inhibitory effect of CELTAC on TDE-induced fibroblast activation, the expression levels of α-SMA and FAP were quantified. For quantitative analysis of α-SMA, TDE-treated NIH-3T3 cells were fixed, permeabilized, and labeled with an Alexa Fluor 488-conjugated anti-α-SMA antibody (614854, BioLegend, San Diego, CA, USA). Cells were analyzed by flow cytometry (Guava easyCyte, Millipore Sigma), and the MFI was measured using FlowJo Software (BD Life Sciences, Franklin Lakes, NJ, USA). For Western blot analysis of FAP, total cellular protein was extracted using RIPA lysis buffer, and equal amounts of protein (10 μg per lane) were separated by 10% sodium dodecyl sulfate-polyacrylamide gel electrophoresis (SDS-PAGE). The proteins were then transferred onto 0.2-μm nitrocellulose membranes (Bio-Rad, Hercules, CA, USA), which were subsequently blocked with EveryBlot Blocking Buffer (Bio-Rad). The membranes were incubated overnight at 4 °C with primary antibodies against FAP (PA5-51057, 1:1000, Invitrogen, Waltham, MA, USA) and β-actin (4970S, 1:1000, Cell Signaling Technology Inc., Danvers, MA, USA), followed by incubation with HRP-conjugated anti-rabbit secondary antibodies (ab6721, 1:10,000, Abcam, Cambridge, UK). Protein bands were visualized using an enhanced chemiluminescence (ECL) substrate (34580, Thermo Fisher Scientific Inc., Waltham, MA, USA) and captured with the ChemiDoc XRS+ System (Bio-Rad).

### Confocal imaging analysis of F-actin

To visualize the cytoskeletal remodeling associated with fibroblast-to-CAF differentiation, NIH-3T3 cells were seeded onto confocal dishes at a density of 1 × 10⁵ cells per dish. After 24 h, the cells were washed twice with DPBS and treated with TDEs pre-incubated with or without the various peptide variants (AX, GS0, GS2) in serum-free DMEM. Following a 48-h incubation, the cells were washed twice with DPBS and fixed with 4% formaldehyde for 20 min at RT. To allow for intracellular staining, the fixed cells were permeabilized with 0.1% Triton X-100 for 5 min. For F-actin staining, the cells were incubated with Fluorescein Phalloidin (HY-K0902, MedChemExpress, Monmouth Junction, NJ, USA) for 30 min at RT in the dark. Nuclei were subsequently counterstained with Hoechst (Thermo Fisher Scientific Inc.) for 10 min. After two final washes with DPBS, high-resolution fluorescence images were acquired using a ZEISS LSM 980 confocal laser scanning microscope (Carl Zeiss, Oberkochen, Germany).

### Transwell migration assay

To evaluate the migratory capacity of TDE-induced CAFs, a chemotaxis assay was performed using Transwell inserts (6.5-mm diameter, 8.0-μm pore size; Corning, NY, USA). Prior to the assay, TDEs (2 × 10⁹ particles/mL in PBS) were incubated with or without 2 μM of the respective peptides for 2 h at RT and subsequently passed through a 0.22-μm syringe filter. NIH-3T3 cells (2 × 10⁴ cells/well) were seeded into the upper chamber of the Transwell inserts in serum-free DMEM containing the pre-treated TDEs. To induce fibroblast-to-CAF differentiation, the cells were maintained under these conditions for 48 h, with serum-free media also placed in the bottom chamber. Following the induction period, the medium in the bottom chamber was replaced with complete medium (10% FBS) to serve as a chemoattractant. After an additional 24 h of incubation, the cells that had successfully migrated to the lower surface of the membrane were washed with PBS, fixed with 4% formaldehyde, and stained with crystal violet. The non-migrated cells on the upper surface were carefully removed with a cotton swab. The number of migrating cells was quantified by capturing images at three random fields per insert using a Nikon Eclipse Ti-U bright-field microscope (Tokyo, Japan).

### CAF-mediated 4T1 invasion assay

To evaluate the paracrine effect of TDE-induced CAFs on tumour cell invasion, conditioned media (CM) were harvested from NIH-3T3 cells following differentiation. Briefly, NIH-3T3 cells (2 × 10⁵ cells/well) were seeded in 6-well plates and incubated overnight. The cells were then treated for 48 h with TDEs according to the procedure described in the previous section. Following the induction of CAF differentiation, the supernatant (CAF-CM) was collected and centrifuged to remove cellular debris. The invasive potential of 4T1 cells in response to CAF-CM was assessed using Transwell inserts (6.5-mm diameter, 8.0-μm pore size; Corning) coated with Matrigel (354248, Corning, NY, USA). 4T1 cells (2 × 10⁴ cells/well) were seeded into the Matrigel-coated upper chamber. The previously collected CAF-CM from each experimental group was placed in the bottom chamber to serve as a chemoattractant. Following 24 h of incubation, the 4T1 cells that had invaded through the Matrigel matrix to the lower surface of the membrane were washed with PBS, fixed with 4% formaldehyde, and stained with crystal violet. The subsequent quantification and imaging procedures were performed as described in the migration assay section.

### *In vivo* TDEs pharmacokinetics and biodistribution analysis

To investigate the impact of CELTAC on the systemic circulation and organ-specific accumulation of TDEs, *in vivo* pharmacokinetics (PK) and biodistribution (BD) experiments were performed. Mice were intravenously injected with Cy5.5-labeled TDEs via the tail vein. At 30 min post-injection of TDEs, the respective peptide variants (AX, GS0, and GS2) were intravenously administered. The AX peptide was given at a dose of 20 μg/mouse, and the other variants were administered at equimolar doses. At pre-determined time points (2, 6, 12, and 24 h), blood samples were collected and centrifuged to isolate plasma. Simultaneously, major organs (liver, spleen, lungs, kidneys, and heart) were harvested and weighed. To quantify the accumulated Cy5.5-labeled TDE signal, each tissue sample was homogenized using a bead beater (Homogenize kit A; InnogeneTech, Gimpo, Korea) and a FastPrep-24™ Classic homogenizer (InnogeneTech). The fluorescence intensity in the plasma and tissue homogenates was measured using a microplate reader (BioTek Instruments). The fluorescence signals from the organs were normalized to the respective tissue weights and expressed as MFI per milligram of tissue (MFI/mg_tissue_).

### Adoptive CD8α^+^ T lymphocytes isolation and activation

To obtain tumour-primed T lymphocytes for ACT, 8-week-old female BALB/c mice were subcutaneously injected with 1 × 10⁶ 4T1 tumour cells. Ten days post-tumour inoculation, tumour-draining lymph nodes (TDLNs) were harvested and mechanically dissociated through a cell strainer to prepare a single-cell suspension. CD8α⁺ T lymphocytes were subsequently isolated via negative selection using a CD8α⁺ T Cell Isolation Kit (130-104-075, Miltenyi Biotec) and LS columns (Miltenyi Biotec) according to the manufacturer’s instructions. For *ex vivo* activation, the isolated CD8α⁺ T lymphocytes were cultured for 48 h in RPMI 1640 medium supplemented with 1× non-essential amino acids (M7145, MilliporeSigma), 50 μM β-mercaptoethanol (60-24-2, MilliporeSigma), and 20 ng/mL of recombinant IL-2 (PeproTech). The cells were stimulated with plate-bound anti-CD3ε (5 μg/mL, BioLegend) and soluble anti-CD28 (2 μg/mL) antibodies.

### *In vivo* and *ex vivo* T lymphocytes trafficking analysis

To track the systemic distribution and tumour infiltration of adoptively transferred T lymphocytes, the activated CD8α⁺ T lymphocytes were fluorescently labeled with DiD (1,1’-dioctadecyl-3,3,3’,3’-tetramethylindodicarbocyanine perchlorate), a lipophilic near-infrared tracer. Briefly, the activated T lymphocytes (1 × 10⁶ cells/mL) were incubated with DiD dye at a final concentration of 5 μg/mL (diluted from a 5 mg/mL stock in DMSO) for 10 min at 37 °C in the dark. To ensure the complete removal of unbound dye and minimize background fluorescence, the labeled cells were washed once by centrifugation in complete medium. The cells were then resuspended in PBS, and an equal number of labeled T lymphocytes were administered via tail vein injection into 4T1 tumour-bearing mice.

To investigate the systemic trafficking kinetics and tumour-infiltration efficiency of adoptively transferred T lymphocytes, longitudinal fluorescence imaging was performed using the Lago-X system (SPECTRAL AmiX, Spectral Instruments Imaging, Tucson, AZ, USA). Mice were intravenously injected with DiD-labeled CD8α⁺ T lymphocytes, and whole-body fluorescence images were captured at predetermined time points (12, 24, 48, 72, 96, and 120 h). All images were acquired with a fixed exposure time of 60 s to ensure consistent quantification across groups. At the terminal time point (120 h post-injection), mice were euthanized, and the tumours along with major organs (liver, lungs, spleen, kidneys, and heart) were harvested for ex vivo imaging. The fluorescence intensity in both whole-body and excised tissues was quantified and analyzed using Aura Imaging Software (Spectral Instruments Imaging).

### *In vivo* therapeutic efficacy of CELTAC with ACT combination

To establish an orthotopic breast cancer model, 1 × 10⁵ 4T1 cells were suspended in 100 μL of a 1:1 (v/v) mixture of RPMI 1640 medium and Matrigel and subsequently implanted into the left fourth mammary fat pad of 5-week-old female BALB/c mice. When the average tumor volume reached approximately 100 mm³ (day 6), the mice were randomly divided into six experimental groups: (1) PBS, (2) ACT only, (3) ACT+AX, (4) ACT+GS0, (5) GS2 only, and (6) ACT+GS2. Treatments were initiated on day 7, with mice receiving daily intravenous tail vein injections of the AX peptide (20 μg/mouse) or equimolar doses of the other variants for five consecutive days. For groups receiving ACT, lymphodepletion was induced on day 11 via a single intraperitoneal injection of cyclophosphamide (4 mg/mouse). On day 12, activated tumor-primed CD8α⁺ T lymphocytes —isolated and activated as described in the previous section—were administered intravenously at a dose of 5 × 10⁵ cells per mouse. To support the intratumoral proliferation and persistence of the transferred T lymphocytes, recombinant IL-12 (60 ng/mouse) was administered via intratumoral injection. Tumor growth and systemic toxicity were monitored every two days until day 24. Tumor volumes (V) were calculated using the formula: V = 0.5 × length × width². Body weights were recorded simultaneously to assess the safety profile of the combination therapy. On day 25, all mice were euthanized, and the tumors were harvested and weighed for final efficacy evaluation.

### Flow cytometric analysis of TILs

To evaluate the anti-tumour immune response within the TME, tumour tissues were enzymatically dissociated into single-cell suspensions using a Tumour Dissociation Kit and a gentleMACS Dissociator (Miltenyi Biotec), followed by sequential filtration through 70- and 40-μm cell strainers ^49^. To enhance the detection sensitivity of various immune cell populations, CD45⁺ leukocytes were isolated using CD45 Microbeads (Miltenyi Biotec) according to the manufacturer’s instructions. The isolated TILs were then incubated with TruStain FcX (101320, BioLegend) to block non-specific binding and subsequently stained with PE/Dazzle 594-conjugated anti-CD3 (100245, BioLegend) and Alexa Fluor 488-conjugated anti-CD8α (100723, BioLegend) for CTL analysis. For Treg identification, cells were labeled with Pacific Blue-conjugated anti-CD25 (102021, BioLegend) and PE/Dazzle 594-conjugated anti-CD4 (100455, BioLegend), followed by fixation and permeabilization using a Cytofix/Cytoperm (BD Biosciences) to allow for intracellular labeling with Alexa Fluor 488-conjugated anti-Foxp3 (126406, BioLegend). All samples were acquired using a flow cytometer (FACSAria Fusion, BD Biosciences), and the data were analyzed with FlowJo software (BD Life Sciences).

### Quantification of circulating exosomal PD-L1

To evaluate the efficacy of CELTAC in reducing systemic exosomal PD-L1 levels, 4T1 orthotopic tumour-bearing mice were prepared as described in the previous section. When the tumours were established, the mice were randomly assigned to four groups: PBS, AX, GS0, and GS2. One day after the final injection, blood samples were collected and centrifuged at 12,000 rpm for 20 min to isolate the plasma. TDEs were then isolated from the plasma using a Total Exosome Isolation Kit (from plasma) (Invitrogen, Carlsbad, CA, USA) according to the manufacturer’s instructions. The concentration of PD-L1 within the isolated TDE fraction was quantified using a mouse PD-L1 ELISA kit (DY1019, R&D Systems, Minneapolis, MN, USA). The resulting exosomal PD-L1 levels were normalized to the weight of the corresponding tumour tissue to ensure an accurate comparison across groups.

### Evaluation of lung metastasis

To assess the anti-metastatic efficacy of the CELTAC and ACT combination therapy, lung tissues were harvested from 4T1 tumour-bearing mice on day 25. Macroscopic analysis: For the visualization of surface metastatic nodules, lungs were intratracheally perfused with a 15% India ink solution. The lungs were then washed and fixed in Fekete’s solution (70 mL of 95% ethanol, 10 mL of formalin, 5 mL of glacial acetic acid, and 15 mL of deionized water) to bleach the metastatic nodules (white), allowing for clear macroscopic identification. Histopathological analysis: For microscopic evaluation, lung tissues were paraffin-embedded and sectioned. The sections were stained with hematoxylin and eosin (H&E) and scanned using a high-resolution microscope slide scanner (Axio Scan.Z1, Carl Zeiss, Oberkochen, Germany).

### Immunofluorescence staining of the lung

To evaluate the remodeling of the pre-metastatic and metastatic niches, lung cryosections were subjected to immunofluorescence staining. The tissue sections were fixed in ice-cold acetone, blocked with 1% bovine serum albumin (BSA) in PBS for 1 h, and subsequently incubated overnight at 4 °C with target-specific fluorophore-conjugated primary antibodies. To identify CAFs and MDSCs, the following antibodies were utilized: Alexa Fluor 647-conjugated anti-α-SMA (614856, BioLegend, 1:100), FITC-conjugated anti-CD11b (101205, BioLegend, 1:100), and Alexa Fluor 647-conjugated anti-Ly6C (128010, BioLegend, 1:50).

## Statistics

All statistical analyses were performed using GraphPad Prism 8 software (GraphPad Software, San Diego, CA, USA). Data are presented as the mean ± standard deviation (SD), as specified in the figure legends. For comparisons between multiple experimental groups, t-test or one-way analysis of variance (ANOVA) was employed. The number of independent biological replicates (n) for each experiment is indicated in the corresponding figure legends. To ensure objectivity and minimize bias, both data collection and outcome assessments were performed by investigators blinded to the experimental conditions and group allocations. Statistical significance is denoted as follows: \**p*<0.05, \*\**p*<0.01, \*\*\**p*<0.001, \*\*\*\**p*<0.0001, *n.s*. indicates “not significant.”

## Data availability

All data supporting the results in this study are included in the main text and its Supplementary Information. The raw and analysed datasets generated during the study are available for research purposes from the corresponding author on reasonable request.

## Acknowledgements

This work was supported by grants from the National Research Foundation of Korea (NRF) funded by the Korean government (MSIT) (No. RS-2023-00256265, RS-2024-00405818, and RS-2025-02263016), the Korean Fund for Regenerative Medicine (KFRM) funded by the Korean government (the Ministry of Science and ICT and the Ministry of Health & Welfare) (No. 25A0102L1), and the Technology Innovation Program (RS-2025-04752969, Development of tumour microenvironment-responsive reactive oxygen species-producing nanosensitizer) funded by the Ministry of Trade, Industry & Resources (MOTIE, Korea).

## Author information

These authors contributed equally: So Hee Kim, Chan Ho Kim

## Author contributions

S.H.K., C.H.K., and J.H.P designed the study and wrote the paper. S.H.K., C.H.K., H.K., C.L., C.H.L., M.H., J.C., and S.J.K. performed in vitro and in vivo experiments. S.H.K., C.H.K., and J.H.P. analysed the data. J.H.P. supervised the project and secured funding. All authors reviewed, edited and approved the paper.

## Corresponding authors

Correspondence to Jae Hyung Park.

## Reference

1 Gong, N. et al. Tumour-derived small extracellular vesicles act as a barrier to therapeutic nanoparticle delivery. Nat. Mater. 23, 1736–1747, (2024).

2 Fang, T. et al. Tumour-derived exosomal miR-1247-3p induces cancer-associated fibroblast activation to foster lung metastasis of liver cancer. Nat. Commun. 9, 191, (2018).

3 Kalluri, R. The biology and function of fibroblasts in cancer. Nat. Rev. Cancer 16, 582–598, (2016).

4 Ding, G. et al. Pancreatic cancer-derived exosomes transfer miRNAs to dendritic cells and inhibit RFXAP expression via miR-212-3p. Oncotarget 6, 29877, (2015).

5 Singh, B. et al. Extracellular vesicle-derived miRNA-182-5p educates macrophages towards an immunosuppressive phenotype in pancreatic cancer. Signal Transduct. Target. Ther. 11, 31, (2026).

6 Cooks, T. et al. Mutant p53 cancers reprogram macrophages to tumour supporting macrophages via exosomal miR-1246. Nat. Commun. 9, 771, (2018).

7 Li, X. et al. Reactive oxygen species reprogram macrophages to suppress antitumour immune response through the exosomal miR-155-5p/PD-L1 pathway. J. Exp. Clin. Cancer Res. 41, 41, (2022).

8 Bruns, H. et al. CLL-cell-mediated MDSC induction by exosomal miR-155 transfer is disrupted by vitamin D. Leukemia 31, 985–988, (2017).

9 Chen, J. et al. Tumour-derived extracellular vesicles: bridging communication and next-generation theranostics. Biomed. Pharmacother. 193, 118815, (2025).

10 Hoshino, A. et al. Tumour exosome integrins determine organotropic metastasis. Nature 527, 329–335, (2015).

11 Li, Y. et al. Invasion and metastasis in cancer: molecular insights and therapeutic targets. Signal Transduct. Target. Ther. 10, 57, (2025).

12 Dillekås, H., Rogers, M. S. & Straume, O. Are 90% of deaths from cancer caused by metastases? Cancer Med. 8, 5574–5576, (2019).

13 Oliveira, F. D. et al. vCPP2319 interacts with metastatic breast cancer extracellular vesicles (EVs) and transposes a human blood-brain barrier model. Heliyon 10, (2024).

14 Im, E.-J. et al. Sulfisoxazole inhibits the secretion of small extracellular vesicles by targeting the endothelin receptor A. Nat. Commun. 10, 1387, (2019).

15 Shin, J. M. et al. Sulfisoxazole Elicits Robust Antitumour Immune Response Along with Immune Checkpoint Therapy by Inhibiting Exosomal PD-L1. Adv. Sci. 9, e2103245, (2022).

16 Son, S. et al. Repurposing macitentan with nanoparticle modulates tumour microenvironment to potentiate immune checkpoint blockade. Biomaterials 276, 121058, (2021).

17 Wu, J. et al. Exosome-inhibiting polymeric sonosensitizer for tumour-specific sonodynamic immunotherapy. Adv. Mater. 36, 2400762, (2024).

18 Shin, S. et al. Curvature-sensing peptide inhibits tumour-derived exosomes for enhanced cancer immunotherapy. Nat. Mater. 22, 656–665, (2023).

19 Kim, C. H. et al. Combating small extracellular vesicle-mediated immunological barriers in the tumour microenvironment via strategically activatable PEGylated peptides. Signal Transduct. Target. Ther. 11, (2026).

20 Chen, G. et al. Exosomal PD-L1 contributes to immunosuppression and is associated with anti-PD-1 response. Nature 560, 382–386, (2018).

21 Daassi, D., Mahoney, K. M. & Freeman, G. J. The importance of exosomal PDL1 in tumour immune evasion. Nat. Rev. Immunol. 20, 209–215, (2020).

22 Yang, L. et al. Sequential responsive nano-PROTACs for precise intracellular delivery and enhanced degradation efficacy in colorectal cancer therapy. Signal Transduct. Target. Ther. 9, 275, (2024).

23 Zhao, L., Zhao, J., Zhong, K., Tong, A. & Jia, D. Targeted protein degradation: mechanisms, strategies and application. Signal Transduct. Target. Ther. 7, 113, (2022).

24 Rosenberg, S. A. & Restifo, N. P. Adoptive cell transfer as personalized immunotherapy for human cancer. Science 348, 62–68, (2015).

25 Rodrigo, B. N., Miranda, Y. O., Corria-Osorio, J., Coukos, G. & Harari, A. Immune correlates and mechanisms of TIL therapy efficacy: current insights and knowledge gaps. Trends Cancer, (2025).

26 Zhang, D. K. et al. Subcutaneous biodegradable scaffolds for restimulating the antitumour activity of pre-administered CAR-T cells. *Nat*. Biomed. Eng 9, 268–278, (2025).

27 Lee, E.-J. et al. Investigating the effect of linker peptides on the fragmentation of Fc-fusion proteins in transient gene expression of mammalian cells. Process Biochem. 147, 625–629, (2024).

28 Chang, H. N. et al. Blocking of the PD-1/PD-L1 interaction by ad-peptide antagonist for cancer immunotherapy. Angew. Chem.-Int. Edit. 54, 11760–11764, (2015).

29 Mirdita, M. et al. ColabFold: making protein folding accessible to all. Nature methods 19, 679–682, (2022).

30 Lakins, M. A., Ghorani, E., Munir, H., Martins, C. P. & Shields, J. D. Cancer-associated fibroblasts induce antigen-specific deletion of CD8+ T Cells to protect tumour cells. Nat. Commun. 9, 948, (2018).

31 Yan, Z. et al. Cancer-associated fibroblast-derived exosomal miR-18b promotes breast cancer invasion and metastasis by regulating TCEAL7. Cell Death Dis. 12, 1120, (2021).

32 Qian, B.-Z. et al. CCL2 recruits inflammatory monocytes to facilitate breast-tumour metastasis. Nature 475, 222–225, (2011).

33 McGinnis, C. S. et al. The temporal progression of lung immune remodeling during breast cancer metastasis. Cancer Cell 42, 1018–1031. e1016, (2024).

34 Keklikoglou, I. et al. Chemotherapy elicits pro-metastatic extracellular vesicles in breast cancer models. Nature cell biology 21, 190–202, (2019).

35 Ackermann, J. et al. Mechanistic insight for T-cell exclusion by cancer-associated fibroblasts in human lung cancer. eLife 13, (2025).

36 Liu, Y. et al. Molecular phenotypes and spatial archetypes: A new framework for cancer-associated fibroblasts. Cancer Cell, (2026).

37 Jespersen, H. et al. Clinical responses to adoptive T-cell transfer can be modeled in an autologous immune-humanized mouse model. Nat. Commun. 8, 707, (2017).

38 Liu, Z. et al. Immunosuppression in tumour immune microenvironment and its optimization from CAR-T cell therapy. Theranostics 12, 6273, (2022).

39 Suryadevara, C. M. et al. Preventing Lck activation in CAR T cells confers Treg resistance but requires 4-1BB signaling for them to persist and treat solid tumours in nonlymphodepleted hosts. Clin. Cancer Res. 25, 358–368, (2019).

40 Fu, J., Yu, A., Tang, J., He, B. & Chen, W. Adoptive CD8(+) T cell therapy generates immunological memory to inhibit melanoma metastasis. American journal of translational research 12, 7262–7274, (2020).

41 Celià-Terrassa, T. & Kang, Y. Metastatic niche functions and therapeutic opportunities. Nature cell biology 20, 868–877, (2018).

42 Joshi, S. & Sharabi, A. Targeting myeloid-derived suppressor cells to enhance natural killer cell-based immunotherapy. Pharmacol. Ther. 235, 108114, (2022).

43 Duan, M. et al. CD11b immunophenotyping identifies inflammatory profiles in the mouse and human lungs. Mucosal immunology 9, 550–563, (2016).

44 Jutila, M. A. et al. Ly-6C is a monocyte/macrophage and endothelial cell differentiation antigen regulated by interferon-gamma. European journal of immunology 18, 1819–1826, (1988).

45 Marleau, A. M., Chen, C. S., Joyce, J. A. & Tullis, R. H. Exosome removal as a therapeutic adjuvant in cancer. Journal of translational medicine 10, 134, (2012).

46 Orme, J. J. et al. Therapeutic plasma exchange clears circulating soluble PD-L1 and PD-L1-positive extracellular vesicles. Journal for immunotherapy of cancer 8, (2020).

47 Jackman, J. A. et al. Therapeutic treatment of Zika virus infection using a brain-penetrating antiviral peptide. Nat. Mater. 17, 971–977, (2018).

48 Kim, S. H. et al. Glycoengineered stem cell-derived extracellular vesicles for targeted therapy of acute kidney injury. Biomaterials 318, 123165, (2025).

49 Han, K. H. et al. Immunogenic extracellular vesicles derived from endoplasmic reticulum-stressed tumour cells: Implications as the therapeutic cancer vaccine. ACS Nano 18, 199–209, (2023).

