## Supplementary data for "Circulating exosomal PD-L1-targeting chimera for enhanced adoptive T cell transfer"

CONTACT: Jae Hyung Park (jhpark1@skku.edu), School of Chemical Engineering, College of Engineering, Sungkyunkwan University (SKKU), Suwon 16419, Republic of Korea

### Supplementary Methods

#### Materials and Methods

**Characterization of EVs** The expression levels of PD-L1 on TDEs were quantified using a mouse PD-L1 ELISA kit (DY1019-05, R&D Systems) according to the manufacturer’s instructions. For Western blot analysis, TDEs were lysed in radioimmunoprecipitation assay (RIPA) buffer and briefly sonicated. Following a 20-min incubation on ice, the lysates were concentrated using an Amicon Ultra centrifugal filter unit (MWCO = 3 kDa; Sigma-Aldrich, St. Louis, MO, USA). Total protein concentrations of the cell lysates and TDEs were determined via a BCA protein assay (Thermo Fisher Scientific, Rockford, IL, USA). Equal amounts of protein were resolved by 8–12% sodium dodecyl sulfate-polyacrylamide gel electrophoresis (SDS-PAGE) and transferred onto 0.2-μm nitrocellulose membranes (Bio-Rad, Hercules, CA, USA). Membranes were blocked with EveryBlot blocking buffer (Bio-Rad) and incubated overnight at 4 °C with the following primary antibodies: anti-β-actin (clone D6A8, 4970S, Cell Signaling Technology, Danvers, MA, USA, 1:1000), anti-CD9 (clone no. D3H4P, 98327S, Cell Signaling Technology, 1:1000), anti-Alix (clone no. D6I4P, 92880S, Cell Signaling Technology, 1:1000), anti-Calnexin (clone no. C5C9, 2679S, Cell Signaling Technology, 1:1000), and anti-PD-L1 (clone no. D4H1Z, 60475S, Cell Signaling Technology, 1:1000). Following incubation with a horseradish peroxidase-conjugated anti-rabbit secondary antibody (ab6721, Abcam, Cambridge, UK, 1:10,000), protein bands were visualized using an LAS-3000 imaging system (Fujifilm, Tokyo, Japan).

***In vitro* cytotoxicity assay** To determine the cytotoxicity of the synthesized peptides (AX, GS0, and GS2), 4T1 and NIH3T3 cells were seeded into 96-well plates at a density of $1 \times 10^4$ cells/well and cultured for 24 h. The cells were subsequently incubated with varying concentrations of each peptide (0.01 to 20 μM) for 6 h. Cell viability was quantified using a Cell Counting Kit-8 (CCK-8) assay according to the manufacturer’s instructions, and the absorbance was measured at 450 nm using a VersaMax microplate reader (Molecular Devices, San Jose, CA, USA).

### Supplementary Figures

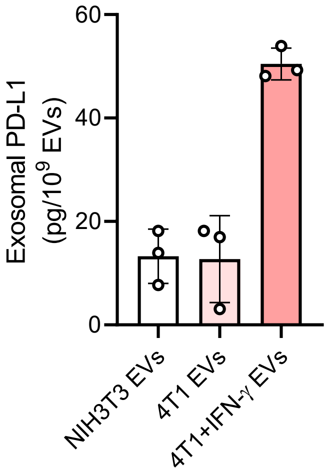


**Supplementary Fig. 1. PD-L1 expression on each EV.** Quantification of exosomal PD-L1 measured by ELISA (*n* = 3)

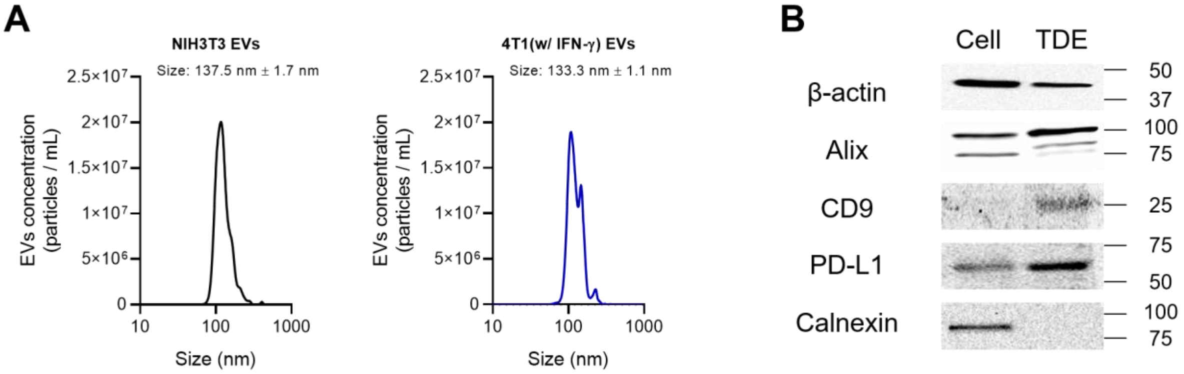


**Supplementary Fig. 2. Characterization of EVs.** (**A**) Size distribution of EVs isolated from NIH-3T3 and 4T1 (w/ IFN-γ) cells, measured by NTA. (**B**) Western blot analysis of TDEs and their cell lysates.

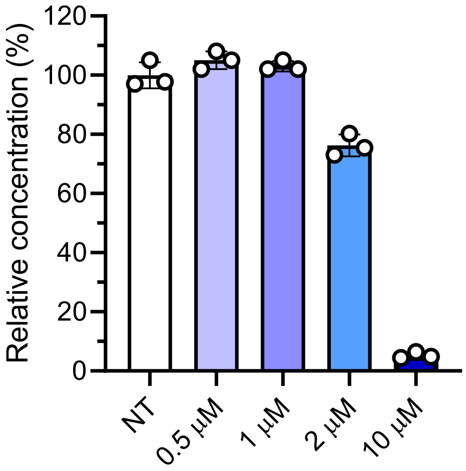


**Supplementary Fig. 3.** Relative change in number concentration of TDEs following incubation with different AX peptide concentrations for 2 hr, as measured by NTA.

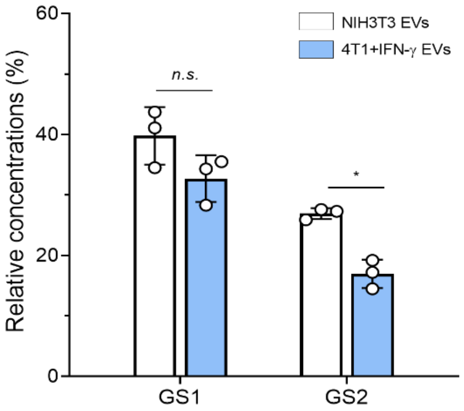


**Supplementary Fig. 4.** Relative change in number concentration of NIH3T3- or 4T1-derived EVs following incubation with GS1 or GS2 peptides for 2 h, as measured by NTA.

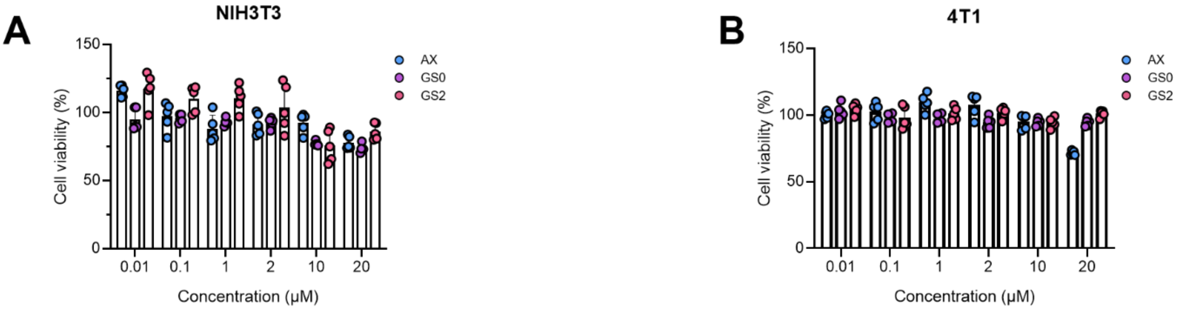


**Supplementary Fig. 5. Effect of CELTAC on mammalian cell viability.** Effect of increasing concentrations of AX, GS0, and GS2 on the viability of non-tumorigenic NIH-3T3 cells (**A**), and 4T1 cells (**B**), as assessed by CCK assay.

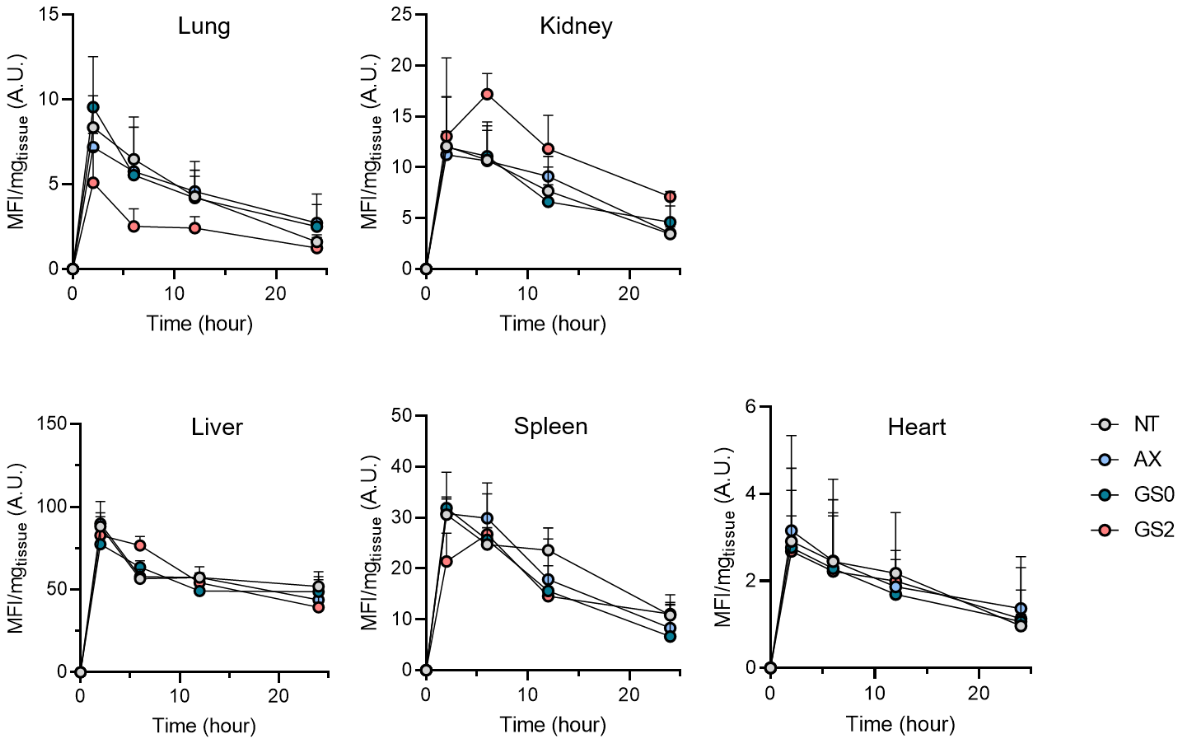


**Supplementary Fig. 6.** Biodistribution profiles of TDEs in major organs following the injection of each peptide ($n = 3$).

### Supplementary Table 1. Material list

| Name | Catalog Number | Manufacturer |
| --- | --- | --- |
| RPMI 1640 medium | RPMI-A | Capricorn |
| Dulbecco’s Modified Eagle’s Medium (DMEM) | DMEM-HPA | Capricorn |
| Antibiotic-antimycotics 100X solution | LS203-01 | Welgene |
| 0.25% trypsin-EDTA | 25200-056 | Gibco |
| Dulbecco’s phosphate-buffered saline (DPBS) | LB001-01 | Welgene |
| Fetal bovine serum (FBS), US origin | FBS-22A | Capricorn |
| Cell Counting Kit-8 | CK04-11 | Dojindo |
| Dimethyl sulfoxide (DMSO) | 3047-4400 | Daejung |
| Mouse IFN-γ Recombinant Protein | 315-05 | PeproTech® |
| Omega membrane filter capsule (MWCO = 100 kDa) | OA100C12 | Pall Corporation |
| Total Exosome Isolation Kit (from plasma) | 4484450 | Invitrogen™ |
| Mouse PD-L1 ELISA Kit | DY1019-05 | R&D Systems |
| DuoSet ELISA Ancillary Reagent Kit | DY008B | R&D Systems |
| Flamma® 675-maleimide | PWM1415 | BioActs |
| UranyLess EM Stain | 22409 | Electron Microscopy Sciences |
| Lead Citrate | 22410 | Electron Microscopy Sciences |
| DiO';<br>DiOC18(3) (3,3'-Dioctadecyloxacarbocyanine Perchlorate) | D275 | Invitrogen™ |
| Alexa Fluor 488-conjugated anti-α-SMA antibody | 614854 | Biolegend |
| RIPA Lysis Buffer, 10X | 20-188 | Millipore |
| Trans-Blot Turbo Transfer Pack, 0.2 µm nitrocellulose, 7 x 8.4 cm | 1704158 | Bio Rad |
| EveryBlot blocking buffer | 12010020 | Bio Rad |
| FAP antibody | PA5-51057 | Invitrogen™ |
| β-actin antibody | 4970S | Cell Signaling Technology |
| CD9 antibody | 98327S | Cell Signaling Technology |
| Alix antibody | 92880S | Cell Signaling Technology |
| PD-L1 antibody | 60475S | Cell Signaling Technology |
| Calnexin antibody | 2679S | Cell Signaling Technology |

| | | |
|---|---|---|
| HRP-conjugated anti-rabbit secondary antibodies | Ab6721 | Abcam |
| 37% formaldehyde solution | 818708 | Sigma-Aldrich |
| Supersignal West Pico Plus | 34580 | Thermo Fisher Scientific Inc. |
| Fluorescein Phalloidin | HY-K0902 | MedChemExpress |
| Hoechst 33342 | 62249 | Thermo Fisher Scientific Inc. |
| Costar 6.5mm Transwell Permeable Support with 8.0µm Pore Polycarbonate (PC) Membrane, Sterile | 3422 | Corning® |
| Crystal violet | 548-62-9 | Sigma-Aldrich |
| Matrigel® Basement Membrane Matrix | CLS354248 | Corning® |
| Cyanine5.5 NHS-ester | 67020 | Lumiprobe |
| Homogenizer kit A | IGT-25ZS-100 | InnogeneTech |
| 10 X RBC Lysis Buffer | 00-4300-54 | Invitrogen™ |
| Halt Protease & Phosphatase Inhibitor Cocktail (100X) | 78442 | Thermo Fisher Scientific Inc. |
| Bovine serum albumin (BSA) | A9418 | Sigma-Aldrich |
| 40 µm Cell Strainer, blue | 352340 | Falcon |
| Cell strainer with 70 µm nylon mesh | 352350 | Falcon |
| MEM Non-essential Amino Acid Solution | M7145 | Sigma-Aldrich |
| CD8α+ T cell isolation kit | 130-104-075 | Miltenyi Biotec |
| LS Column | 130-042-401 | Miltenyi Biotec |
| β-mercaptoethanol | 60-24-2 | Sigma-Aldrich |
| Recombinant IL-2 | 212-12 | PeproTech |
| Anti-CD3ε | 100301 | Biolegend |
| Anti-CD28 | 102101 | Biolegend |
| DiD' oil; $DiIC_{18}(5)$ oil (1,1'-Dioctadecyl-3,3,3',3'-Tetramethylindodicarbocyanine Perchlorate) | D307 | Invitrogen™ |
| Cyclophosphamide | PHR1404 | Sigma-Aldrich |
| Mouse IL-12 Recombinant protein | 210-12 | PeproTech |
| Tumor Dissociation Kit, mouse | 130-096-730 | Miltenyi Biotec |
| MACS Tissue Storage Solution | 130-100-008 | Miltenyi Biotec |
| gentleMACS C Tubes | 130-093-237 | Miltenyi Biotec |
| MS Columns | 130-042-201 | Miltenyi Biotec |

| | | |
| --- | --- | --- |
| CD45 (TIL) MicroBeads, mouse | 130-110-618 | Miltenyi Biotec |
| TruStain FcX™ (anti-mouse CD16/32) Antibody | 101320 | Biolegend |
| PE/Dazzle 594-conjugated anti-mouse CD3 Antibody | 100245 | Biolegend |
| PE/Dazzle 594-conjugated Rat IgG2b, κ Isotype Ctrl Antibody | 400660 | Biolegend |
| Alexa Fluor 488-conjugated anti-mouse CD8a Antibody | 100723 | Biolegend |
| Alexa Fluor 488-conjugated Rat IgG2a, κ Isotype Ctrl Antibody | 400525 | Biolegend |
| Pacific Blue-conjugated anti-mouse CD25 Antibody | 102021 | Biolegend |
| PE/Dazzle 594-conjugated anti-mouse CD4 Antibody | 100455 | Biolegend |
| BD Cytofix/Cytoperm Fixation/Permeabilization Solution Kit | BDB554714 | BD Bioscience |
| Alexa Fluor 488-conjugated anti-mouse Foxp3 Antibody | 126406 | Biolegend |
| Pierce BCA Protein Assay Kits | 23225 | Thermo Fisher Scientific Inc. |
| India Ink | Z64 | Hardy Diagnostics |
| FITC anti-mouse/human CD11b antibody | 101205 | Biolegend |
| Alexa Fluor 647 anti-mouse Ly-6C antibody | 128010 | Biolegend |
| True-Nuclear Transcription Factor Buffer Set | 424401 | Biolegend |
| Alexa Fluor 647 anti-α-Smooth Muscle Actin Antibody | 614856 | Biolegend |
| Alexa Fluor 488 anti-α-Smooth Muscle Actin Antibody | 614854 | Biolegend |
| O.C.T. Compound Cryostat Embedding Medium | 23-730-625 | Scigen |
| DAPI Fluoromount-G | 0100-20 | Southern Biotech |
| Countess Cell Counting Chamber Slides | C10312 | Invitrogen™ |
| PD-10 Column | 17085101 | GE healthcare |
| 10X PBS buffer | OP007A | Biosolution |
| Round bottom test tube, 12x75 mm, 5 mL, with cell strainer | 352235 | Falcon |

**Supplementary Table 2. Peptide List**

| Name | Sequence |
| --- | --- |
| AX | SGSWLRDVWDWICTVLTDFKTWLQSKL |
| GS0 | SGSWLRDVWDWICTVLTDFKTWLQSKLNYSKPTDRQYHF |
| GS1 | SGSWLRDVWDWICTVLTDFKTWLQSKLGGGGSNYSKPTDRQYHF |
| GS2 | SGSWLRDVWDWICTVLTDFKTWLQSKLGGGGSGGGGSNYSKPTDRQYHF |
